# PRIMPOL-mediated repriming plays a predominant role in the response to low replication stress in human cells

**DOI:** 10.64898/2026.12.11.773258

**Authors:** Tiya Jahjah, Guillaume Pinna, Marie Vandamme, Jenny K. Singh, Syoju Endo, Camila C. M. Garcia, Guillaume Piton, Didier Busso, Anna Campalans, Jerome Lebeau, Bunsyo Shiotani, Annabel Quinet

## Abstract

Replication challenges posed by DNA damage are offset by replication stress response mechanisms including fork reversal and primase-polymerase (PRIMPOL)-mediated repriming. Yet, the determinants of pathway usage remain unclear. Here, we investigated how these mechanisms are elicited in response to different doses of DNA-damaging agents as the chemotherapeutic cisplatin. Using a new approach to monitoring replication-associated gaps, we demonstrate that lower doses of these agents trigger repriming by PRIMPOL, promoting timely fork progression and stability while generating post-replicative gaps. Repriming activation in this case is independent of ATR activity and is mediated by reactive oxygen species (ROS). We also show that the accumulation of endogenous ROS by glutathione biosynthesis inhibition elicits PRIMPOL-mediated repriming. Furthermore, we find that the filling of ROS-induced PRIMPOL-mediated gaps formed upon cisplatin is facilitated by ATR activity. Combining ATR inhibition and cisplatin with PARP inhibition induces the persistence of both PRIMPOL-dependent and independent gaps and synergistically impairs cell viability. Importantly, this effect is selective for cancer cells with elevated basal levels of ROS. Together, our findings redefine PRIMPOL-mediated repriming as the predominant response to low replication stress, triggered by ROS. They also suggest replication-associated gaps as a therapeutically exploitable vulnerability in cancers with heightened endogenous ROS levels.

## Introduction

Timely, complete and faithful DNA replication is crucial for genome stability and cell viability. Yet, genome duplication is challenged by DNA damage that block the progression of replicative DNA polymerases and lead to replication stress (RS)^1,2^. Such replication-stalling DNA damages vary in nature and include bulky DNA adducts such as intra-strand crosslinks as well as base damage such as apurinic/apyrimidinic (AP or abasic) sites^2^. These DNA lesions can be induced by byproducts of the cellular metabolism as well as by exogenous agents such as ultraviolet (UV) radiation and anti-cancer therapeutics including ionizing radiation (IR) and cisplatin^1^.

RS can be offset by DNA damage tolerance pathways that ensure replication fork resumption and progression despite the presence of DNA damage. These mechanisms broadly include translesion DNA synthesis (TLS), template switching (TS) and repriming^3,4^. Briefly, during TLS, low-fidelity polymerases replicate across the damaged template, while TS involves the use of the undamaged sister strand as a template for replication and is often error-free. One mode of TS is replication fork reversal, a fork remodeling mechanism facilitated by DNA translocases such as SMARCAL1^5,6^. Fork reversal fosters replication forks stability and possibly DNA damage bypass or repair^5,6^. In homologous recombination (HR)-deficient cells including the ones lacking functional BRCA1 or BRCA2, fork reversal becomes pathological as nascent DNA at unprotected reversed arms is aberrantly degraded by nucleases^4–6^. In HR-proficient cells, fork reversal has been associated to active fork slowing^7–9^. Conversely, repriming enables timely fork restart upon *de novo* DNA primer synthesis downstream of the DNA lesion by the DNA primase and polymerase PRIMPOL^10–13^. As a consequence, DNA lesions are left unreplicated at post-replicative single-stranded (ss)DNA gaps that are filled in later on by TLS or TS^14–16^.

A growing body of evidence points to fork reversal being a general mechanism that acts as a first responder to RS^8,17–20^. Repriming was instead shown to act mostly as a “back-up” pathway when fork reversal is suppressed, or when PRIMPOL is upregulated or hyper-active, in particular in HR-deficient cells^3,18,20–26^. At the same time, repriming by PRIMPOL was reported to be active in cells exposed to UV-C, benzo[a]pyrene diol epoxide (BPDE) or methylmethanosulfonate (MMS) and upon induction of APOBEC3A expression^10,16,27–30^. These apparent conflicting observations raise the possibility that the nature and/or the load of DNA damage define the mechanism of RS response activated at damaged replication forks^3^. Supporting this notion, previous studies have shown different RS responses in HR-deficient cells to varying concentrations of hydroxyurea (HU), a ribonucleotide reductase (RNR) inhibitor that depletes the pool of dNTPs and induces oxidative stress^31,32^. Specifically, high HU doses triggering fork slowing or nascent DNA degradation in HR-deficient cells were shown to induce fork reversal^33–35^. By contrast, lower HU doses induce post-replicative gaps specifically in HR-deficient cells^36–38^. Yet, the molecular mechanisms underlying the formation of these gaps in this context remain elusive, and whether these observations can be generalized to DNA-damaging agents remains unknown.

In this study, we investigated how the dose of DNA-damaging agents including cisplatin and UV-C influence RS response pathway “choice” at damaged forks in human cells. We found that, in contrast to higher doses of these agents, lower doses do not induce phenotypes associated with fork reversal, namely fork slowing and fork degradation in HR-deficient cells. Using a combination of microscopy-based single cell and single-molecule DNA fiber approaches, we demonstrate that they elicit instead repriming by PRIMPOL and the accumulation of post-replicative gaps. In this context, repriming is not exclusive to BRCA1-deficient cells and is not activated by ATR. Instead, repriming is driven by an increase in reactive oxygen species (ROS) levels. These observations reveal that repriming plays a predominant role in the response to low level of RS. Moreover, we found that PRIMPOL-dependent gaps formed upon low RS are filled-in in an ATR-dependent manner. ATR inhibition leads to the accumulation of unrepaired PRIMPOL-dependent gaps, whereas PARP inhibition induces persistent gaps that are mostly PRIMPOL-independent. Treating cells with cisplatin and co-inhibiting ATR and PARP induce an elevated number of persistent gaps and highly impact cancer cells viability, particularly those harboring heightened basal ROS levels. Collectively, our results establish a new paradigm for PRIMPOL-mediated repriming in the response to low RS and suggest that gaps can be exploited in cancer cells with high levels of endogenous ROS.

## Results

### Lowering the cisplatin dose triggers post-replicative gaps in both BRCA1-deficient and proficient cells

Previous studies have shown that while high concentrations of HU induce fork reversal, lower concentrations of the same agent lead to the accumulation of post-replicative gaps, specifically in BRCA1/2-deficient cells^33,35–37^. We sought to investigate whether varying the dose of DNA-damaging agents could have a similar effect. For that, we performed DNA fiber assays in BRCA1-null human ovarian cancer cells UWB1.289 acutely exposed to two doses of cisplatin. Cells were pulse-labelled with a first thymidine analog CldU (in green) for 20 min and then with a second thymidine analog IdU (in red) concomitantly with either 50 or 150 µM cisplatin for 1 h (Fig. 1a). Upon 150 µM cisplatin exposure, IdU tracts were significantly shorter, recapitulating previous reports showing that reversed forks are degraded in BRCA1-deficient cells^20^. Lowering the cisplatin dose by 3-fold abrogated this shortening phenotype as IdU tract lengths were comparable to those of untreated cells (Fig. 1a). Yet, exposure to 50 µM cisplatin for 1 h induced a robust increase in chromatin-bound RPA in S-phase cells compared to untreated cells, similarly to treatment with 150 µM cisplatin, indicating the accumulation of single-stranded (ss)DNA (Extended Data Fig. 1a). We hypothesized that ssDNA would arise at post-replicative gaps that fall below the detection resolution of the DNA fiber assay. To test this, we performed the S1 nuclease-modified DNA fiber assay (named S1 fiber assay hereafter), an approach that combines the use of the ssDNA-specific S1 nuclease with the DNA fiber assay^39,40^ (Fig. 1a). IdU tracts were sensitive to S1 nuclease cleavage upon 50, but not 150 µM cisplatin (Fig. 1a), pointing to the accumulation of post-replicative gaps only under the lower cisplatin dose. Similar results were observed with the non-cancerous cells RPE-1 BRCA1 KO (Extended Data Fig. 1b), excluding cell-type specificity. These data indicate that while cell exposure to 150 µM cisplatin for 1 h elicits fork reversal, lowering the cisplatin dose to 50 µM for 1 h triggers post-replicative gap accumulation instead.

**Figure 1.**
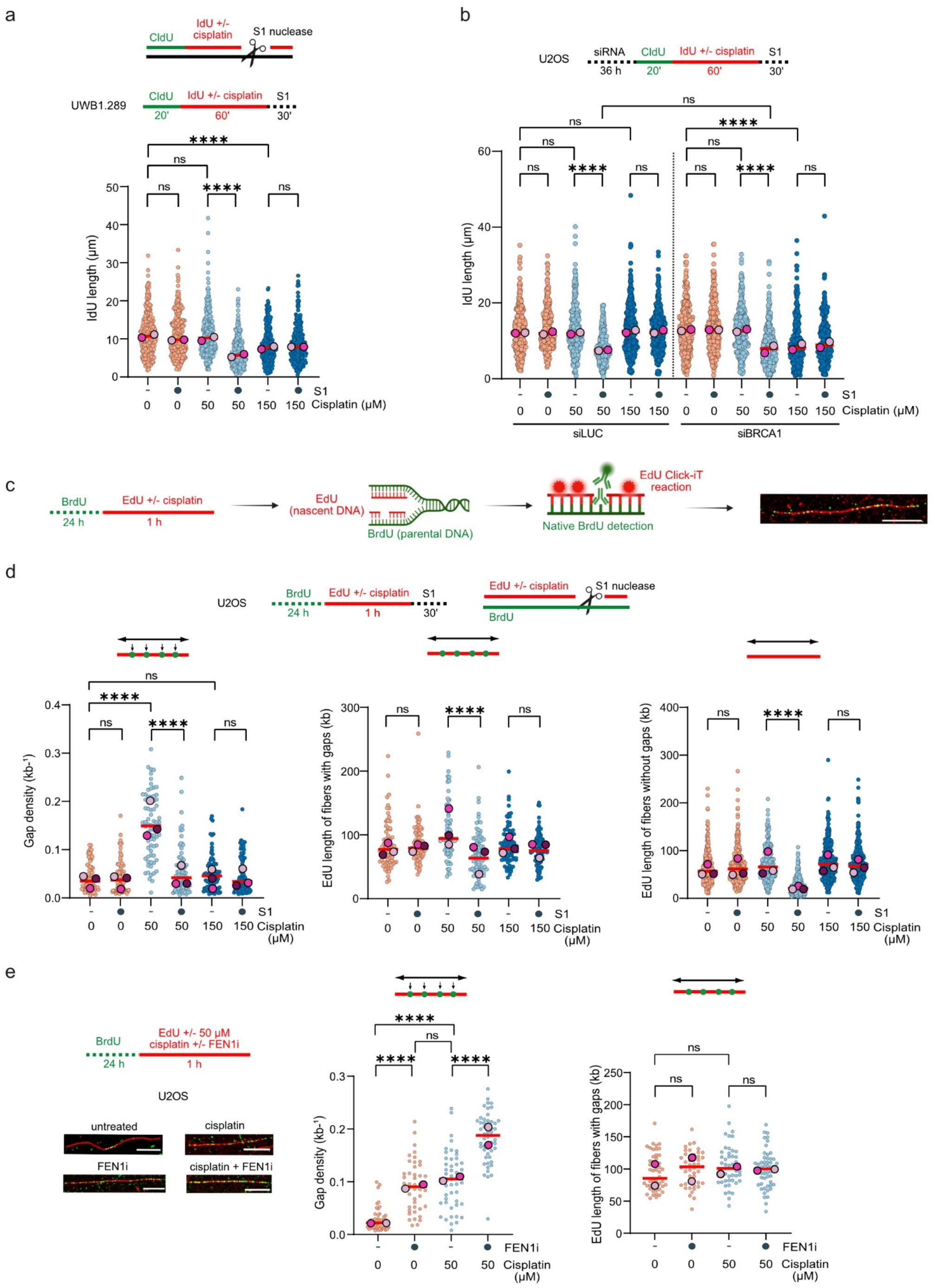
Lower doses of cisplatin triggers post-replicative gaps in both BRCA1-deficient and proficient cells. **a.** Top, scheme of the S1 fiber assay with cisplatin. Bottom, dot plot and median of IdU tract lengths in in BRCA1-null ovarian cancer cells (UWB1.289) treated with 0, 50 µM or 150 µM cisplatin. (n=2; large dots represent the median values of each biological replicate) ns, non-significant; ****p<0.0001. **b.** Top, scheme of the S1 fiber assay with cisplatin and siRNA depletion. Bottom, dot plot and median of IdU tract lengths in U2OS cells transfected with a control siRNA (siLUC) or a siRNA targeting BRCA1 (siBRCA1). Cells were treated with 0, 50 or 150 µM cisplatin. (n=2; large dots represent the median values of each biological replicate) ns, non-significant; ****p<0.0001. **c.** Scheme and representative image of the Single Molecule Analysis of Gaps (SMAG) with cisplatin. Cells are incubated with BrdU for 24 h to label parental DNA followed by an incubation with EdU with or without cisplatin treatment for 1 h to label nascent DNA. A native BrdU detection combined with a click reaction to detect EdU allows visualization of ssDNA gaps on nascent DNA. **d.** Top, scheme of the SMAG assay in combination with the S1 nuclease. Bottom, dot plot and median of gap density (left), EdU length of corresponding fibers (middle) and EdU length of fibers without gaps (right). (n=3, large dots represent the median values of each biological replicate) ns, non-significant; ****p<0.0001. **e.** Scheme and representative images of the SMAG assay with FEN1 inhibitor (FEN1i) and/or cisplatin. Dot plot and median of gap density (left) and EdU length of the correspondent fibers (right) in U2OS cells treated with 50 µM cisplatin and/or 10 µM FEN1i (HY-123834). (n=2, large dots represent the median values of each biological replicate) ns, non-significant; ****p<0.0001. Scale bar: 10 µm

We then tested whether gap accumulation upon a 1 h treatment with 50 µM cisplatin is specific to BRCA-deficiency as reported for low doses of HU^37,38^. We siRNA-depleted BRCA1 in human osteosarcoma U2OS cells and performed the S1 fiber assay with cisplatin (Fig. 1b and Extended Data Fig. 1c). Upon 150 µM cisplatin, we found that BRCA1-depleted U2OS cells, but not control cells, displayed shortening of IdU tracts, again consistent with reports showing that BRCA proteins protect reversed forks from extensive degradation by nucleases^20,33–35,41^. Upon 50 µM cisplatin, gaps were formed in both control and BRCA1-depleted cells, and in a comparable fashion, as reflected by S1 nuclease sensitivity (Fig. 1b). These results suggest that the lower cisplatin dose promotes post-replicative gap accumulation also in BRCA-proficient cells.

To gain further insights into the gaps formed in this context, we built on the SMART (single-molecule analysis of resected tracts) approach^42^, and developed the SMAG assay (for single-molecule analysis of gaps) to directly visualize ssDNA gaps on nascent DNA at a single-molecule level (Fig. 1c). Briefly, parental DNA is labeled with BrdU and ssDNA is detected upon immunostaining of BrdU in non-denaturing (native) conditions while nascent DNA is labeled with EdU and detected with a click reaction. We performed the SMAG assay in U2OS cells exposed to cisplatin for 1 h concomitantly with EdU pulse-labelling and quantified the density of post-replicative gaps. Treatment with 50 µM cisplatin, but not 150 µM, induced a significant increase in gap density (Fig. 1d, left), supporting data obtained with the S1 fiber assay (Fig. 1b). Importantly, 50 µM cisplatin did not decrease total EdU length of analyzed fibers (Fig. 1d, middle), indicating that the quantification of gap density is an appropriate proxy for the number of gaps within EdU-labelled fibers. Incubation with the S1 nuclease induced a significant decrease in gap density as well as in the length of the corresponding EdU fibers upon 50 µM cisplatin (Fig. 1d). S1 nuclease also generated shorter fibers with no detectable gaps in these settings (Fig. 1d, right). These data confirm the utility of the SMAG approach to assess post-replicative gaps under native conditions.

We then asked whether the SMAG assay could reveal which nascent strand – leading or lagging –accumulates gaps induced upon an acute treatment with 50 µM cisplatin. First, we tested whether the SMAG assay allows detection of post-replicative gaps in only one strand by inhibiting FEN1, a key player in Okazaki fragments ligation. FEN1 inhibition leads to ssDNA gap accumulation on the lagging strand that cannot be detected by S1 fiber assay by DNA spreading since this technique does not separate the two adjacent sister chromatids^43^ (Extended data Fig. 1d). By contrast, the SMAG assay enabled the assessment of lagging strand gaps as FEN1 inhibition led to a significant increase in gap density (Fig. 1e). Interestingly, combining FEN1 inhibition with 50 µM cisplatin treatment for 1 h led to an additive effect on gap density in U2OS cells (Fig. 1e). These observations suggest that, while FEN1 inhibition induces an accumulation of gaps on the lagging strand, an acute treatment with 50 µM cisplatin promotes gaps mainly on the leading strand.

### Lower doses of DNA-damaging agents promote gaps by PRIMPOL-mediated repriming

Gap accumulation in the leading strand is thought to be mainly due to the repriming activity of PRIMPOL in response to RS^10,11,44^. As revealed by proximity ligation assay (PLA), treatment with 50 µM cisplatin for 1 h induced close proximity between PRIMPOL and chromatin-bound RPA in S-phase U2OS cells (Fig. 2a). The specificity of the PLA signal was confirmed by depleting PRIMPOL (Fig. 2a). These results suggest that an acute treatment with 50 µM cisplatin is sufficient to promote PRIMPOL recruitment to ssDNA-bound RPA. Moreover, PRIMPOL siRNA-depletion decreased gap density to control levels in U2OS cells treated with 50 µM cisplatin by SMAG assay without significantly impacting the length of EdU fibers (Fig. 2b and Extended Data Fig. 2a and 2b). Likewise, PRIMPOL-depletion in RPE-1 BRCA1 KO cells or PRIMPOL KO in U2OS cells abrogated IdU tracts sensitivity to the S1 nuclease upon 50 µM cisplatin (Fig. 2c, lanes 1 to 12, and Extended Data Fig. 2a and 2c). Similar results were found by depleting PRIMPOL with an siRNA targeting PRIMPOL 3’UTR (siPP-UTR) in RPE-1 BRCA1 KO cells (Fig 2d). In these cells, doxycycline-inducible expression of exogenous wild-type (WT) PRIMPOL-myc, but not primase-dead mutant (C419G/H426Y, CH) PRIMPOL-myc^10^, complemented depletion of endogenous PRIMPOL by restoring S1 cleavage (Fig 2d and Extended Data Fig. 2d). These data indicate that the primase activity of PRIMPOL is essential for gap formation upon 50 µM cisplatin. Collectively, these data implicate PRIMPOL-mediated repriming in the formation of post-replicative gaps in response to an acute treatment with 50 µM cisplatin.

**Figure 2.**
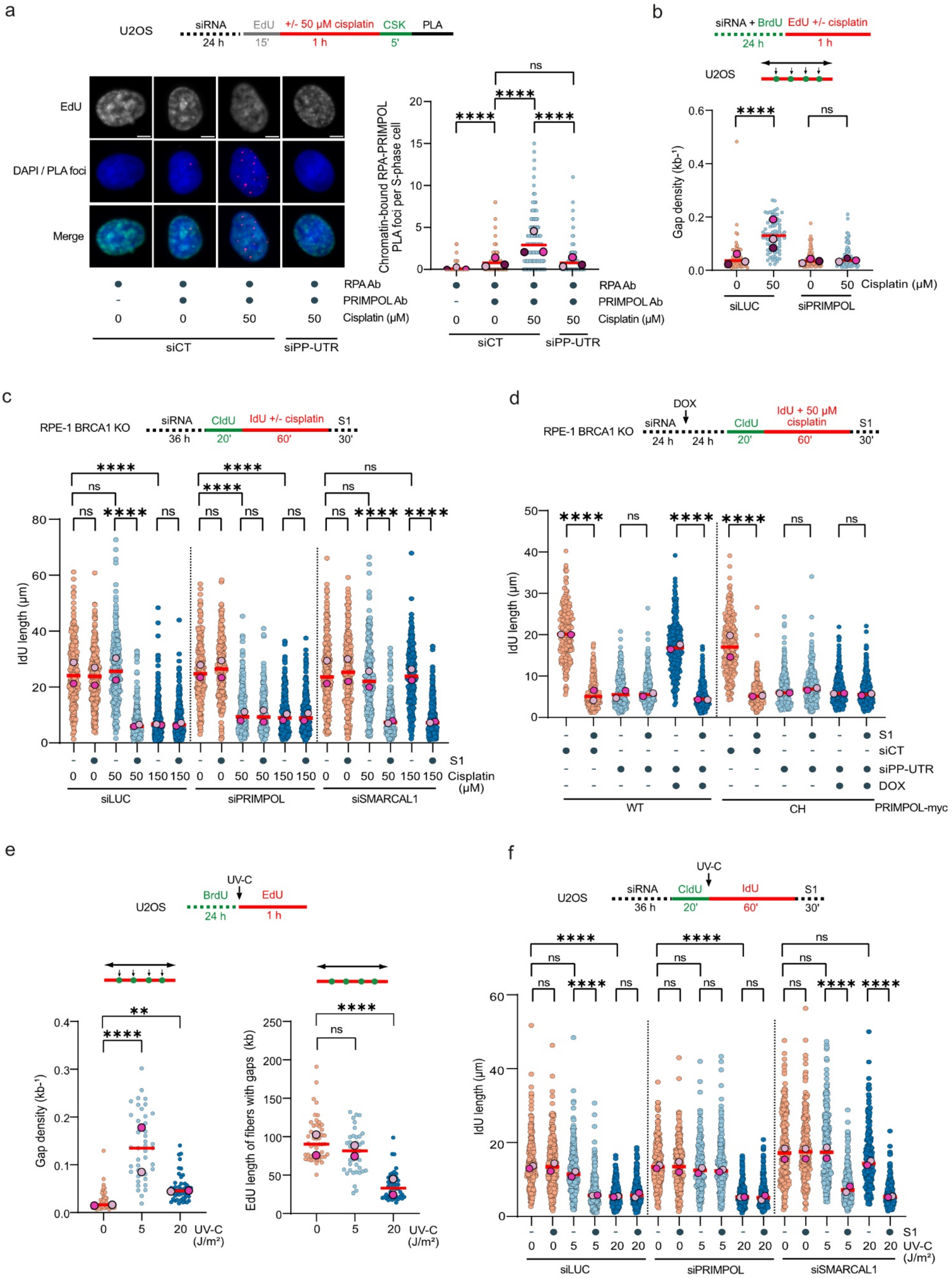
Lower doses of DNA-damaging agents promote gaps by PRIMPOL-mediated repriming. **a.** Top, scheme of the Proximity Ligation assay (PLA) between chromatin-bound RPA and PRIMPOL in S-phase cells. U2OS cells were transfected with a control siRNA (siCT) or an siRNA targeting PRIMPOL 3’UTR (siPP-UTR) and treated with 0 or 50 µM cisplatin. The PLA was performed using antibodies against RPA (RPA Ab) or PRIMPOL (PRIMPOL Ab). Bottom left, representative images. Scale bar: 5 µm. Bottom right, dot plot and average of the mean intensity of chromatin-bound RPA-PRIMPOL foci per S-phase U2OS cell treated with 0 or 50 µM of cisplatin. (n=3, large dots represent the mean values of each biological replicate). ns, non-significant; ****p<0.0001. **b.** Top, scheme of the SMAG assay with cisplatin and siRNA depletion. Bottom, gap density in U2OS cells transfected with a control siRNA (siLUC) or an siRNA targeting PRIMPOL (siPRIMPOL) and treated with 0 or 50 µM cisplatin. (n=3, large dots represent the median values of each biological replicate) ns, non-significant; ****p<0.0001. **c.** Top, scheme of the S1 fiber assay with cisplatin and siRNA depletion. Bottom, dot plot and median of IdU tract lengths in RPE-1 BRCA1 KO cells transfected with a control siRNA (siLUC), or an siRNA targeting PRIMPOL (siPRIMPOL) or SMARCAL1 (siSMARCAL1) and treated with 0, 50 or 150 µM cisplatin. (n=2, large dots represent the median values of each biological replicate) ns, non-significant; ****p<0.0001. **d.** Top, scheme of PRIMPOL complementation approach using the S1 fiber assay with 50 µM cisplatin. Bottom, dot plot and median of IdU tract lengths of RPE-1 BRCA1 KO cells harboring doxycycline (DOX)-inducible wild-type (WT) or primase-dead (CH) PRIMPOL-myc transfected with siRNA control (siCT) or siRNA targeting PRIMPOL (siPP-UTR) and exposed to 50 µM cisplatin. (n=2; large dots represent the median values of each biological replicate) ns, non-significant; ****p<0.0001. **e.** Top, scheme of the SMAG assay with ultraviolet radiation (UV-C). Bottom left, gap density, bottom right, EdU length of corresponding fibers in U2OS cells exposed to 0, 5 or 20J/m^2^. (n=2, large dots represent the median values of each biological replicate) ns, non-significant; ****p<0.0001. **f.** Top, scheme of the S1 fiber assay with UV-C and siRNA depletion. Bottom, dot plot and median of IdU tract lengths in U2OS cells transfected with a control siRNA (siLUC), or an siRNA targeting PRIMPOL (siPRIMPOL) or SMARCAL1 (siSMARCAL1) and exposed to 0, 5 or 20 J/m^2^ UV-C. (n=2; large dots represent the median values of each biological replicate) ns, non-significant; ****p<0.0001.

Repriming by PRIMPOL and fork reversal were previously reported to be alternative pathways in the response to RS^18,20^. We thus sought to assess the involvement of fork reversal in our settings. For this, we repeated the S1 fiber assays in cells treated with cisplatin by depleting the translocase SMARCAL1^14,34,45^. SMARCAL1 depletion rescued nascent DNA degradation in RPE-1 BRCA1 KO cells treated with 150 µM cisplatin (Fig. 2c, lanes 13 to 18, and Extended Data Fig. 2a), consistent with previous reports showing that abrogation of reversed forks suppresses nascent DNA degradation in BRCA-deficient background^20^. SMARCAL1 depletion also rendered IdU tracts sensitive to S1 cleavage in cells treated with 150 µM cisplatin (Fig. 2c), recapitulating studies showing that suppression of fork reversal promotes repriming and gap accumulation^14,20^. By contrast, SMARCAL1 depletion did not impact tracts lengths upon 50 µM cisplatin (Fig. 2c), suggesting that fork reversal does not play a predominant role in this context.

We then investigated whether different doses of other DNA-damaging agents could elicit distinct replication stress responses similarly to cisplatin. For this, we treated U2OS cells with two doses of UV-C or IR. Exposure to a high dose of UV-C, 20 J/m^2^, induced a significant shortening of DNA fiber tracts as detected by SMAG and S1 fiber assays, pointing to a pronounced replication fork stalling (Fig. 2e and Extended Data Fig. 2e), as previously shown^17,40^. This tract shortening was abrogated upon SMARCAL1 depletion (Fig. 2f and Extended Data Fig. 2a), suggesting that fork slowing induced by 20 J/m^2^ UV-C is associated with fork reversal. By contrast, exposure to 5 J/m^2^ did not induce any significant shortening of DNA fiber tracts, but promoted the accumulation of post-replicative gaps as revealed by S1 fiber and SMAG assays (Fig. 2e,f). PRIMPOL depletion abrogated the formation of these gaps (Fig. 2f and Extended Data Fig. 2a). Similarly, 2 Gy IR led to a significant shortening of fiber tracts, whereas exposure to 0.5 Gy induced instead the accumulation of PRIMPOL-dependent gaps (Extended Data Fig. 2f,g). Altogether, our data suggest that, while fork reversal is activated upon higher doses of DNA-damaging agents, PRIMPOL-mediated repriming plays a predominant role in the response to lower doses of the same agents.

### ROS elicit PRIMPOL-mediated repriming upon lower doses of DNA-damaging agents

We then investigated the source of the stress triggering repriming in cells treated with lower doses of DNA-damaging agents. We first explored the role of the well-characterized types of UV-C-induced DNA damage. UV-C irradiation induces primarily intra-strand pyrimidine dimers of two types, cyclobutane pyrimidine dimers (CPDs) and pyrimidine(6-4)pyrimidone (6-4PPs). We have shown that post-replicative gaps accumulate at 6-4PPs in nucleotide excision repair (NER)-deficient cells exposed to 20 J/m^2^ UV-C^40^. Nevertheless, 5 J/m^2^ UV-C is expected to produce 0.01-0.04 photoproducts per Kb^46–48^, which is at least 3-fold lower than the density of gaps detected by SMAG upon this UV-C dose (around 0.15 gaps/Kb, Fig. 2e). This prediction suggests that pyrimidine dimers cannot account for all the gaps induced upon 5 J/m^2^ UV-C. To test this, we established U2OS cell lines stably expressing CPD or 6-4PP photolyases, able to specifically repair CPD or 6-4PP, respectively, in a light-dependent reaction (Extended Data Fig. 3a) ^40^. Supporting our prediction, expression of either CPD or 6-4PP photolyases failed to suppress S1 nuclease sensitivity of IdU tracts upon 5 J/m^2^ and photoreactivation (Extended Data Fig. 3b). These data suggest that gaps are still formed upon 5 J/m^2^ UV-C despite the removal of CPDs or 6-4PPs, and point to a distinct trigger of repriming in this context.

Cisplatin, UV-C, and IR were shown to induce ROS^49–51^. We hypothesized that, upon lower doses of these agents, repriming could be triggered by ROS-induced DNA damage. First, we confirmed that all three agents induce ROS at the doses used in this study. Specifically, using U2OS cells stably expressing a fluorescence based-H_2_O_2_ sensor fused to a nuclear localization signal^52^, we detected a low, yet significant, increase in H_2_O_2_ levels upon 50 and 150 µM cisplatin treatment for 1 h (Fig. 3a). An increase in ROS levels was also observed in U2OS cells treated with 5 or 20 J/m^2^ UV-C, and with 0.5 or 2 Gy IR, using the CellROX green sensor (Fig. 3b and Extended Data Fig. 3c). Next, we investigated whether this low increase in ROS levels is sufficient to trigger gap formation. For this, we tested whether scavenging ROS with N-acetyl-L-cysteine (NAC)^53^ suppresses gap accumulation induced by cisplatin and UV-C. Accordingly, NAC treatment abrogated the increase in gap density induced by 50 µM cisplatin (Fig. 3c, lanes 3 and 6) and 5 J/m^2^ UV-C (Fig. 3d, lanes 3 and 6). Altogether, our data point to ROS induction being the trigger of repriming upon lower doses of DNA-damaging agents.

**Figure 3.**
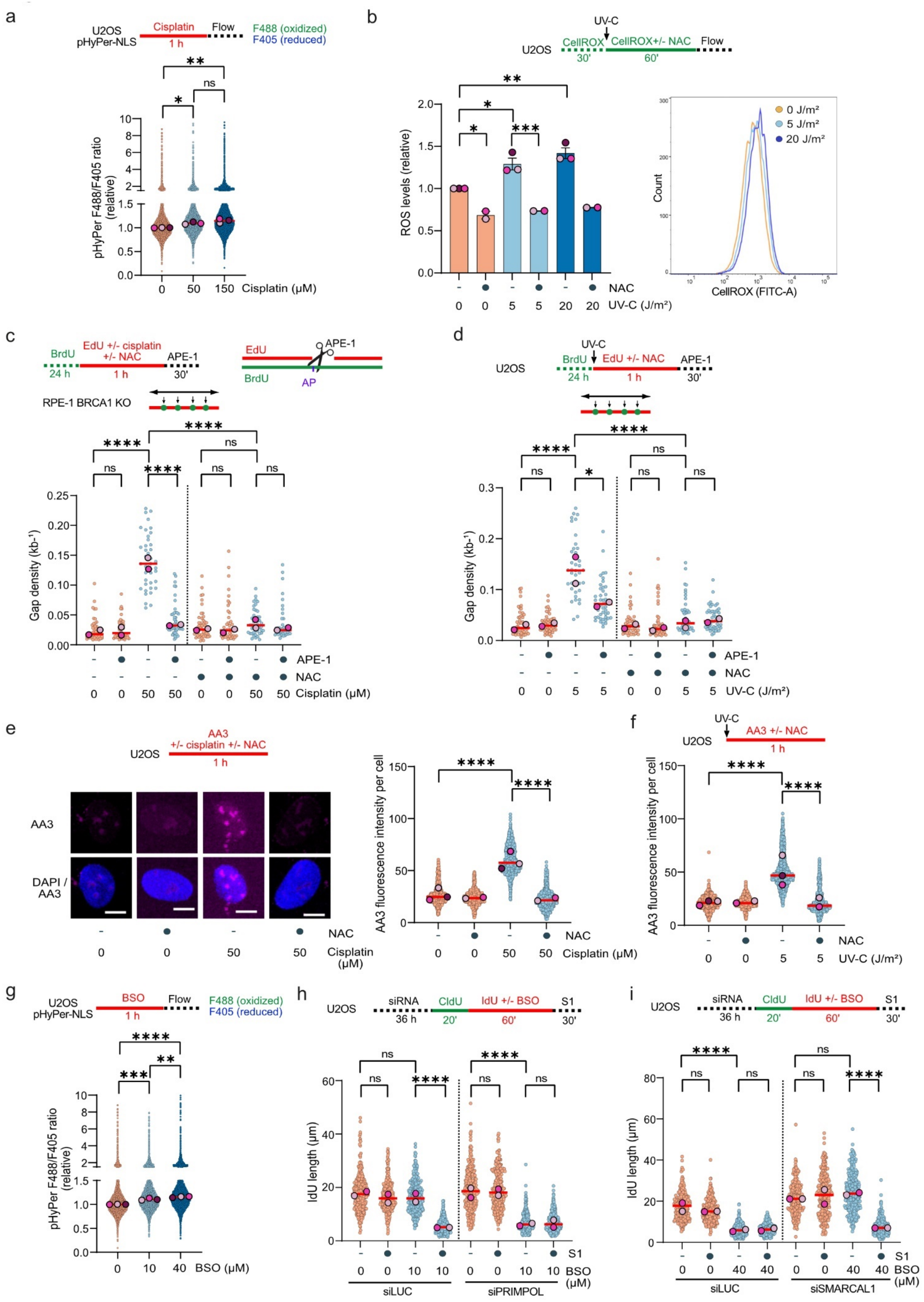
Reactive Oxygen Species (ROS) trigger PRIMPOL-mediated repriming upon lower doses of DNA-damaging agents. **a.** Top, scheme of H_2_O_2_ detection using the sensor pHyPer-NLS. Bottom, pHyper-NLS dot plot and median of oxidized/reduced ratio in U2OS pHyPer-NLS cells treated with 50 or 150 µM cisplatin relative to untreated cells. (n=3; large dots represent the median values of each biological replicate) ns, non-significant; *p<0.05; _∗∗_p<0.01 **b.** Top, scheme of ROS detection by CellROX green. Bottom left, means +/-s.e.m. of ROS levels in U2OS cells exposed to 5 or 20 J/m^2^ UV-C and 1 mM of N-acetyl cystein (NAC) relative to untreated cells. (n=3; large dots represent the mean values of each biological replicate) ns, non-significant; *p<0.05; _∗∗_p<0.01. Bottom right, representative flow cytometry histograms. **c.** Top, scheme of the SMAG assay in combination with the AP endonuclease 1 (APE-1). Bottom, dot plot and median of gap density of RPE-1 BRCA1 KO cells treated with 0 or 50 µM cisplatin and 1 mM of NAC. (n=2, large dots represent the median values of each biological replicate) ns, non-significant; ****p<0.0001. **d.** Top, scheme of the SMAG assay in combination with APE-1. Bottom, dot plot and median of gap density of U2OS cells treated with 0 or 5 J/m^2^ UV-C and 1 mM of NAC. (n=2, large dots represent the median values of each biological replicate) ns, non-significant; ****p<0.0001. **e.** Left, scheme of abasic sites detection by AA3 tag and representative images. Scale bar 10 µm. Right, dot plot and mean intensity of AA3 of U2OS treated with 0 or 50 µM cisplatin and 1 mM of NAC. (n=2 or 3, large dots represent the mean values of each biological replicate) ns, non-significant; ****p<0.0001. **f.** Top, scheme of abasic sites by AA3 tag. Bottom, dot plot and mean intensity of AA3 of U2OS treated with 0 or 5 J/m^2^ UV-C and 1 mM of NAC. (n=2 or 3, large dots represent the mean values of each biological replicate) ns, non-significant; ****p<0.0001. **g.** Top, scheme of H_2_O_2_ detection with the sensor pHyPer-NLS. Bottom, pHyPer-NLS dot plot and median of oxidized/reduced ratio in U2OS pHyPer-NLS cells treated with 10 or 40 µM of L-Buthionine-sulfoximine (BSO) relative to untreated cells. Data from untreated samples are the same as in a (n=3; large dots represent the median values of each biological replicate) ns, non-significant; *p<0.05; ^∗∗^p<0.01 **h.** Top, scheme of the S1 fiber assay with BSO. Bottom, dot plot and median of IdU tract lengths of U2OS cells transfected with siRNA control (siLUC) or siRNA targeting PRIMPOL (siPRIMPOL) and treated with 10 µM BSO. (n=2; large dots represent the median values of each biological replicate) ns, non-significant; ****p<0.0001. **i.** Top, scheme of the S1 fiber assay with BSO. Bottom, dot plot and median of IdU tract lengths of U2OS cells transfected with siRNA control (siLUC) or siRNA targeting SMARCAL1 (siSMARCAL1) and treated with 40 µM BSO. (n=2; large dots represent the median values of each biological replicate) ns, non-significant; ****p<0.0001.

ROS can lead to a range of DNA damage including base oxidation and AP (or abasic) sites^54^. PRIMPOL can bypass AP sites *in vitro*^11,55^, and the accumulation of AP sites induces PRIMPOL-mediated gaps^16,24^. We thus tested whether lower cisplatin and UV-C doses induce gaps embedding AP sites^24^. For that, we combined the AP endonuclease 1 (APE-1) fiber assay^24^ with the SMAG assay to simultaneously assess gap density and APE-1 cleavage of AP sites at gaps. Incubation with APE-1 led to a significant reduction of gap density, as well as a striking shortening of EdU fibers both with or without gaps upon either 5 J/m^2^ UV-C or 50 µM cisplatin (Fig. 3c,d and Extended Data Fig. 3d,e,f,g, lanes 3 and 4). These results demonstrate that gaps induced in these settings contain AP sites. Importantly, the use of the alkoxyamine AA3 that labels AP sites, confirmed the induction of AP sites by these treatments^24,56^, we found that these treatments induce AP sites, which are abrogated by NAC treatment (Fig. 3e,f and Extended Data Fig. 3h). Collectively, these data suggest that ROS-induced AP sites promote the accumulation of gaps upon lower doses of cisplatin and UV-C.

To further test the model that ROS activate repriming, we investigated whether accumulation of endogenous ROS is sufficient to trigger PRIMPOL-dependent gaps. Glutathione (GSH) is a major intracellular antioxidant that neutralizes ROS^57^, and inhibition of glutathione biosynthesis by the buthionine sulfoximine (BSO) increases ROS levels in cells^58,59^. A short treatment with 10 µM BSO in U2OS cells induced an increase in ROS levels comparable to the one observed with 50 µM cisplatin (Fig. 3g and Extended Data Fig. 3i). S1 fiber assays revealed that treatment with BSO leads to the accumulation of post-replicative gaps (Fig. 3h). PRIMPOL silencing abolished sensitivity to the S1 nuclease, and led to IdU tracts shortening upon BSO treatment (Fig. 3h), suggesting that PRIMPOL is required for sustained fork progression in these settings. These data demonstrate that a low increase in ROS levels promotes repriming by PRIMPOL.

Elevated ROS levels have previously been shown to induce fork slowing and reversal in cells treated with HU^32,60,61^. We hypothesized that heightened ROS may have a differential impact on replication fork dynamics according to its levels. As a low increase in ROS levels triggers PRIMPOL-mediated repriming (Fig. 3g,h), we reasoned that a higher increase in ROS levels would activate fork reversal. To test this, we treated cells with 40 µM BSO, which further impacted GSH levels and generated an increased H_2_O_2_ accumulation compared to 10 µM (Fig. 3g and Extended Data Fig. 3i,j), and performed the S1 fiber assay in U2OS cells. Accordingly, fiber tracts became shorter than in untreated conditions, and were insensitive to S1 nuclease cleavage, pointing to a fork slowing. SMARCAL1 depletion rescued this shortening and induced post-replicative gaps (Fig. 3i), as observed upon higher doses of cisplatin and UV-C (Fig. 2c,f). These findings suggest that a higher BSO dose triggers fork reversal, plausibly through the induction of heightened ROS levels.

### ATR activity is dispensable for repriming activation upon lower doses of DNA-damaging agents

ATR activity was shown to promote repriming to compensate for loss of fork reversal factors, or when ATR is hyper active^22,26^. We asked whether ATR activity was involved in repriming activation upon lower doses of UV-C and cisplatin. Treatment with 62.5 nM of VE-821, a specific ATR inhibitor (ATRi), did not prevent gap accumulation induced by 50 µM cisplatin or 5 J/m^2^ UV-C (Fig. 4a,b and Extended Data Fig. 4a). Importantly, this low dose of VE-82^20^ did not induce new origin firing (Extended Data Fig. 4b), avoiding confounding effects. We then sought to validate these findings using a second ATRi, VE-822 (berzosertib). To exclude the possibility that ATRi concentration was too low to inhibit repriming, we utilized VE-822 at a high concentration (1 µM) and in combination with the CDC7 inhibitor XL-413 that inhibits the firing of new origins caused by ATR inhibition (Extended Data Fig. 4c)^22^. This combination of inhibitors yielded similar results as with ATRi VE-821 in cells treated with 50 µM cisplatin (Fig. 4a and Extended Data Fig. 4d). Altogether, these results show that lower doses of UV-C and cisplatin promote repriming independently of ATR activity. Interestingly, ATR inhibition in RPE-1 BRCA1 KO cells treated with 150 µM cisplatin and in U2OS cells exposed to 20 J/m^2^ rescued fibers shortening, while inducing gap accumulation (Fig. 4a,b and Extended Data Fig. 4d). These data phenocopy SMARCAL1 depletion (Fig. 2c) and support the model whereby ATR activity is required for fork reversal^9^.

**Figure 4.**
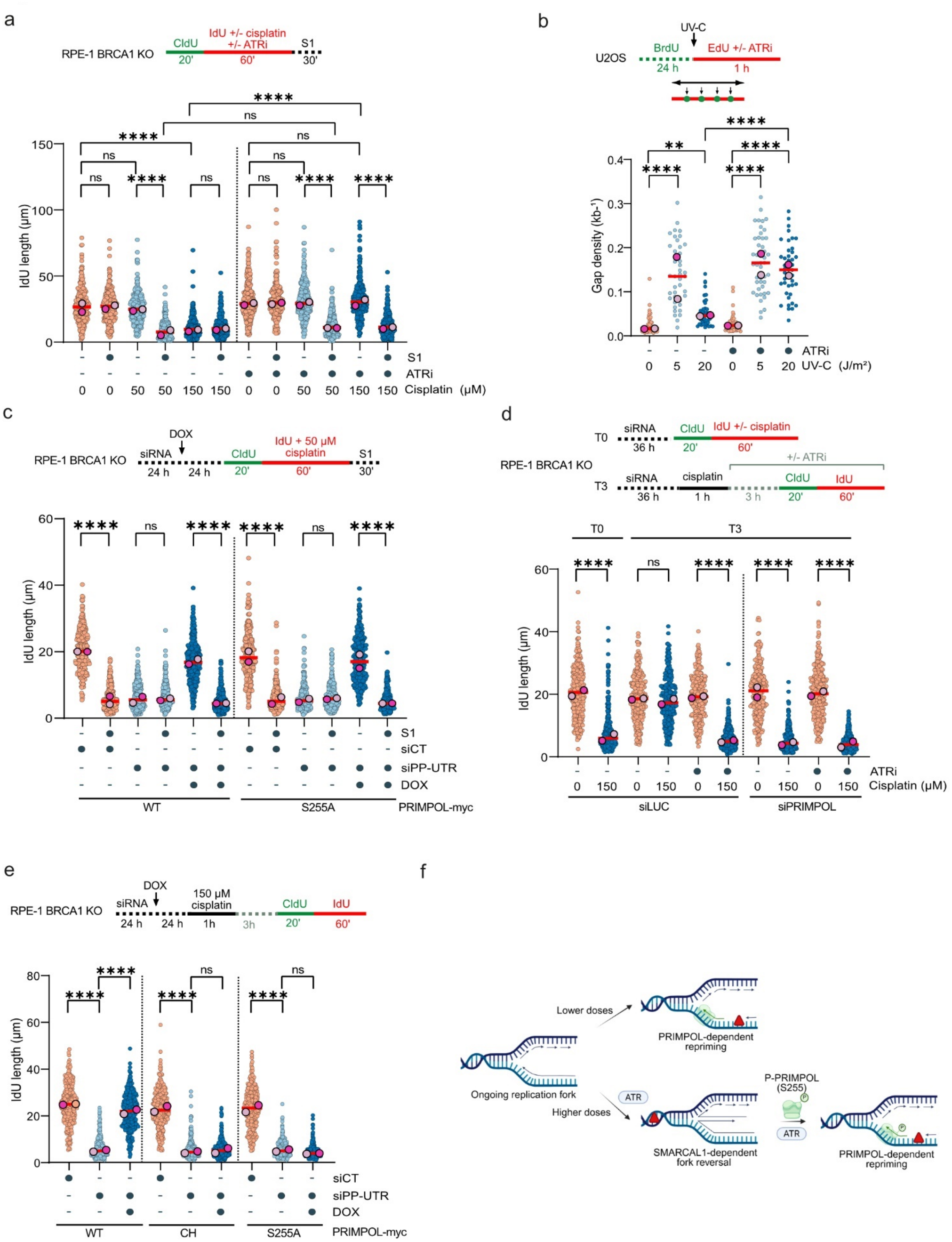
Impact of ATR activity and PRIMPOL phosphorylation at S255. **a.** Top, scheme of the S1 fiber assay with cisplatin and ATR inhibitor (ATRi). Bottom, dot plot and median of IdU tract lengths in RPE-1 BRCA1 KO cells treated concomitantly with 0, 50 or 150 µM cisplatin and 62.5 nM of ATRi VE-821. (n=2; large dots represent the median values of each biological replicate). ns, non-significant; ****p<0.0001. **b.** Top, scheme of the SMAG assay with UV-C and ATRi. Bottom, gap density in U2OS cells exposed to 0, 5 or 20J/m^2^ with or without 62.5 nM VE-821. Data from conditions without ATRi are the same as in Fig. 2d (n=2, large dots represent the median values of each biological replicate) ns, non-significant; ****p<0.0001. **c.** Top, scheme of PRIMPOL complementation approach using the S1 fiber assay with 50 µM cisplatin. Bottom, dot plot and median of IdU tract lengths of RPE-1 BRCA1 KO cells harboring doxycycline (DOX)-inducible wild-type (WT) or non-phosphorylatable (S255A) PRIMPOL-myc transfected with siRNA control (siCT) or siRNA targeting PRIMPOL (siPP-UTR) and exposed to 50 µM cisplatin. Data from WT samples are the same as in Fig. 2d (n=2; large dots represent the median values of each biological replicate) ns, non-significant; ****p<0.0001. **d.** Top, scheme of the DNA fiber assay immediately (T0) or 3 h (T3) after 150 µM cisplatin. Bottom, dot plot and median of IdU tract lengths of RPE-1 BRCA1 KO cells transfected with siRNA control (siLUC) or siRNA targeting PRIMPOL (siPRIMPOL) +/-62.5 nM of ATRi VE-821 at T0 or T3 after 150 µM cisplatin treatment. (n=2; large dots represent the median values of each biological replicate) ns, non-significant; ****p<0.0001. **e.** Top, scheme of PRIMPOL complementation approach using DNA fiber assay 3 h after 150 µM cisplatin. Bottom, dot plot and median of IdU tract lengths of RPE-1 BRCA1 KO cells harboring doxycycline (DOX)-inducible wild-type (WT), primase-dead (CH) or non-phosphorylatable (S255A) PRIMPOL-myc transfected with siRNA control (siCT) or siRNA targeting PRIMPOL (siPP-UTR) 3 h after 150 µM cisplatin treatment. (n=2; large dots represent the median values of each biological replicate) ns, non-significant; ****p<0.0001. **f.** Model: Lower doses of DNA-damaging agents trigger repriming independently of ATR activity and PRIMPOL phosphorylation. Higher doses of the same agents induce ATR activation which first promotes fork reversal, and then triggers repriming by inducing PRIMPOL phosphorylation on its Serine 255A.

Our results pointing to the dispensability of ATR activity for repriming triggered by lower doses of cisplatin and UV-C suggest that PRIMPOL phosphorylation at S255 by ATR/CHK1 pathway^22,26^ may not be required for repriming in this context. We tested that idea by performing complementation assays in S1 fiber assay using RPE-1 BRCA1 KO cells expressing doxycycline-inducible WT PRIMPOL-myc, or S255A PRIMPOL-myc, a non-phosphorylatable S255 PRIMPOL mutant and depleted for endogenous PRIMPOL with siPP-UTR^26^ (Fig. 4c and Extended Data Fig. 2d). Strikingly, induction of both WT and S255A PRIMPOL-myc rescued the effects of PRIMPOL depletion by restoring IdU tract length and S1 nuclease sensitivity (Fig. 4c). In line with our observations with ATR inhibition, these data indicate that PRIMPOL phosphorylation at S255A is not required for repriming upon lower cisplatin dose.

### ATR activity and PRIMPOL phosphorylation at S255 mediate repriming activation after fork reversal

As mentioned above, ATR can promote repriming when hyperactive^22,26^. As ATR promotes fork reversal in response to higher cisplatin and UV-C doses (Fig. 4a,b)^9^, we hypothesized that sustained ATR activity might lead to PRIMPOL phosphorylation and activation downstream of fork reversal. To test that idea, we employed RPE-1 BRCA1 KO cells treated with 150 µM cisplatin whereby tract shortening is a proxy for reversed forks (Fig. 2c), and performed the DNA fiber assay 3 h after treatment. At this time point, DNA fibers were no longer short (Fig. 4d, lanes 3 and 4), likely reflecting that reversed forks had restarted, as previously shown^62^. ATR inhibition during the 3 h recovery period as well as PRIMPOL depletion abrogated such recovery (Fig. 4d, lanes 5 to 10), implicating both PRIMPOL and ATR activity in a late mechanism at play after fork reversal, possibly promoting the restart of reversed forks.

Next, we tested whether PRIMPOL primase activity and phosphorylation at S255 play a role after fork reversal. We repeated DNA fiber assays 3 h after a 1 h treatment with 150 µM cisplatin in the RPE-1 BRCA1 KO cell lines expressing inducible PRIMPOL constructs described above (Fig. 4e and Extended Data Fig. 2d). PRIMPOL depletion with siPP-UTR abrogated the recovery of DNA fibers shortening, and this could be complemented by expression of WT PRIMPOL-myc, but not CH PRIMPOL-myc nor PRIMPOL-myc S255A (Fig. 4e). Collectively, these observations suggest that repriming is activated downstream of fork reversal upon PRIMPOL phosphorylation at S255 possibly *via* ATR activity (Fig. 4f).

### ATR inhibition partially disrupts the filling of PRIMPOL-dependent gaps induced upon lower cisplatin dose

Recent works have implicated ATR in the filling of PRIMPOL-dependent gaps^16,63^. Having excluded a role for ATR in repriming activation upon an acute exposure to 50 µM cisplatin (Fig. 4a,b), we investigated ATR implication downstream of gap formation, in the filling of gaps induced in these settings. We assessed phosphorylation of CHK1 and RPA, two substrates of ATR, at different time points after initial gap formation over the course of 48 h by western blot (Fig. 5a and Extended Data Fig. 5a). Both CHK1 and RPA were phosphorylated 1 h post gap formation (Fig. 5a and Extended Data Fig. 5a), suggesting that gap formation triggers ATR activation, as recently shown^27^. As CHK1 and RPA phosphorylation peaked around 16 h after cisplatin treatment, we reasoned that after this time-point, gaps were filled-in, alleviating CHK1 and RPA phosphorylation. Accordingly, SMAG assays revealed that 16 h post cisplatin treatment, gap density was back to the levels of the untreated condition (Fig. 5b,c and Extended Data Fig. 5b,c,d,e lanes 1 to 4). ATR inhibition during the 16 h recovery-period significantly impaired gap filling as the density of gaps was still high, albeit not to the same levels as immediately after cisplatin treatment (T0) (Fig. 5b and Extended Data Fig. 5b, lanes 2 and 6). PRIMPOL depletion suppressed gap accumulation upon ATR inhibition, showing that ATR promotes the filling of PRIMPOL-dependent gaps induced in these settings (Fig. 5b, lanes 6 and 14).

**Figure 5.**
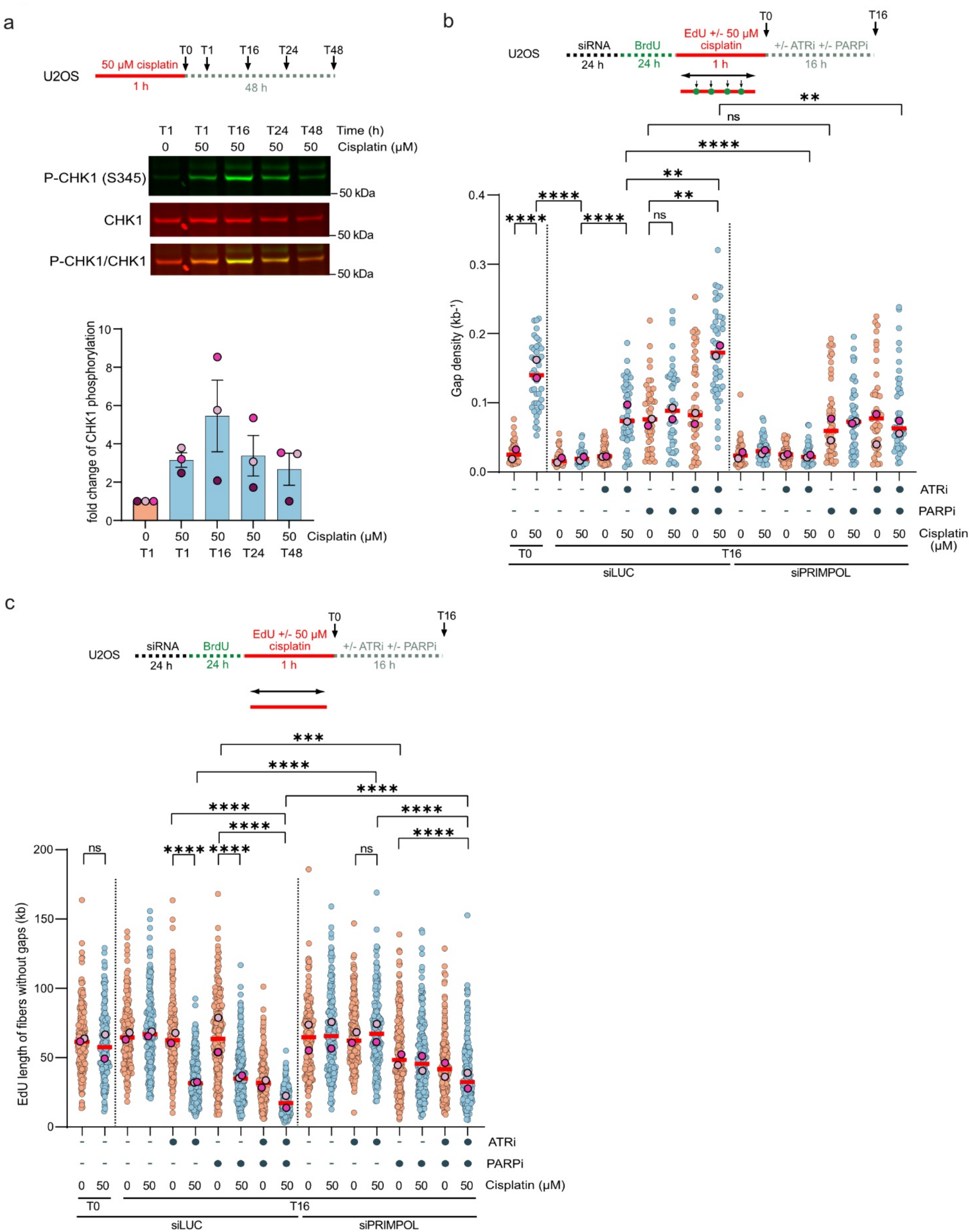
Co-inhibition of ATR and PARP leads to persistent gaps following exposure to lower cisplatin dose. **a.** Top, scheme of western blot analysis. U2OS cells were treated with 50 µM of cisplatin for 1 h and were let recover in fresh medium before collection after 1 h (T1), 16 h (T16), 24 h (T24) or 48 h (T48). Bottom, P-Chk1 (S345, green) and total Chk1 (red) expression in U2OS cells. A western blot representative of three independent experiments is shown. Protein level quantification of p-Chk1 normalized with Chk1 (n=3). **b.** Top, scheme of the SMAG assay. U2OS cells transfected with siRNA control (siLUC) or siRNA targeting PRIMPOL (siPRIMPOL) were treated with 0 or 50 µM cisplatin. Cells were either collected immediately (T0) or let recover with or without 62.5 nM VE-821 (ATRi), and/or 10 µM olaparib (PARP inhibitor, PARPi) for 16 h (T16). Bottom, dot plot and median of gap density. (n=2, large dots represent the median values of each biological replicate) ns, non-significant; ^∗∗^p<0.01; ****p<0.0001. **c.** Top, scheme of the SMAG assay as in (b). Bottom, dot plot and median of EdU length of fibers without gaps in same samples as in (b). (n=2, large dots represent the median values of each biological replicate) ns, non-significant; ****p<0.0001.

### PARP inhibition induces the accumulation of mainly PRIMPOL-independent gaps

The partial gap filling defect caused by ATR inhibition prompted us to test an additional strategy to interfere with gap filling such as by PARP inhibition^16,25^. First, by SMAG assay, PARP inhibition with Olaparib for 16 h alone led to a significant increase in gap density (Fig. 5b and Extended Data Fig. 5b lanes 3 and 7), in agreement with the notion that Olaparib promotes gap accumulation^25,64^. Olaparib-induced gaps were only slightly impacted by PRIMPOL depletion (Fig. 5b, lanes 7 and 15), suggesting that these gaps arise mainly independently of PRIMPOL and likely on the lagging strand, as recently suggested^65,66^. Surprisingly, PARP inhibition during the recovery-period after cisplatin treatment did not lead to an increase in gap density compared to Olaparib alone (Fig. 5b and Extended Data Fig. 5b, lanes 7 and 8). These data indicate that Olaparib does not impair the filling of PRIMPOL-dependent gaps induced by an acute exposure to 50 µM cisplatin. Exposing cells to Olaparib concomitantly with the combinatory treatment of cisplatin and ATRi led to an additive increase in gap density that was partially suppressed upon PRIMPOL depletion (Fig. 5b, lanes 6 to 18). Collectively, these results reveal two different sources of persistent gaps: unfilled PRIMPOL-dependent gaps that accumulate upon the combinatory treatment of cisplatin and ATRi, and PRIMPOL-independent gaps induced by sustained Olaparib exposure presumably located on the lagging strand.

### Co-inhibition of ATR and PARP leads to viability loss following exposure to low cisplatin dose in cancer cells

We next sought to investigate the impact of the accumulation of persistent gaps on genome stability. While inhibition of ATR and/or PARP during the recovery-period after cisplatin treatment only mildly impacted the lengths of EdU fiber with gaps after cisplatin treatment (Extended Data Fig. 5c,e), it led to a drastic shortening of EdU fibers without gaps (Fig. 5c and Extended Data Fig. 5d). Specifically, two by two combinations of the three drugs significantly decreased the length of EdU fiber with no detectable gaps compared to untreated conditions or single treatments. As for the gap density, PRIMPOL depletion rescued shortening of EdU fibers without gaps observed in cells treated with ATRi after cisplatin treatment, but not in cells treated with Olaparib and cisplatin or ATRi (Fig. 5b,c). Co-inhibition of ATR and PARP after cisplatin treatment provoked a further and significant shortening of EdU fibers lengths with no gaps, that was partially rescued by PRIMPOL depletion (Fig. 5c). Since the lengths of these EdU fibers were not impacted by the 1 h cisplatin treatment (Fig. 5c), this shortening observed 16 h later likely reflects breakage of these DNA fibers after initial gap formation. Our observations suggest that unfilled PRIMPOL-dependent gaps and gaps that accumulate upon sustained PARP inhibition may convert into DNA double-stranded breaks, leading to shorter fibers without gaps. Persistency of these gaps caused by the combined treatment with cisplatin and inhibitors of ATR and PARP possibly leads to an additive number of breaks. Similar results were observed by assessing 53BP1 nuclear bodies (NB) in G1-phase cells 48 h after chronic treatment with a low dose of cisplatin (0.5 µM) and with inhibitors of ATR and PARP (Fig 6a and Extended Data Fig. 6a). These data indicate that both PRIMPOL-mediated gaps that accumulate upon the combinatory treatment with a low cisplatin dose and ATRi and Olaparib-induced gaps lead to persistent under-replicated DNA transmitted to daughter cells^67^. Collectively, these data suggest that the accumulation of unresolved gaps induced by PRIMPOL and by PARP inhibition leads to an important build-up of genome instability.

**Figure 6.**
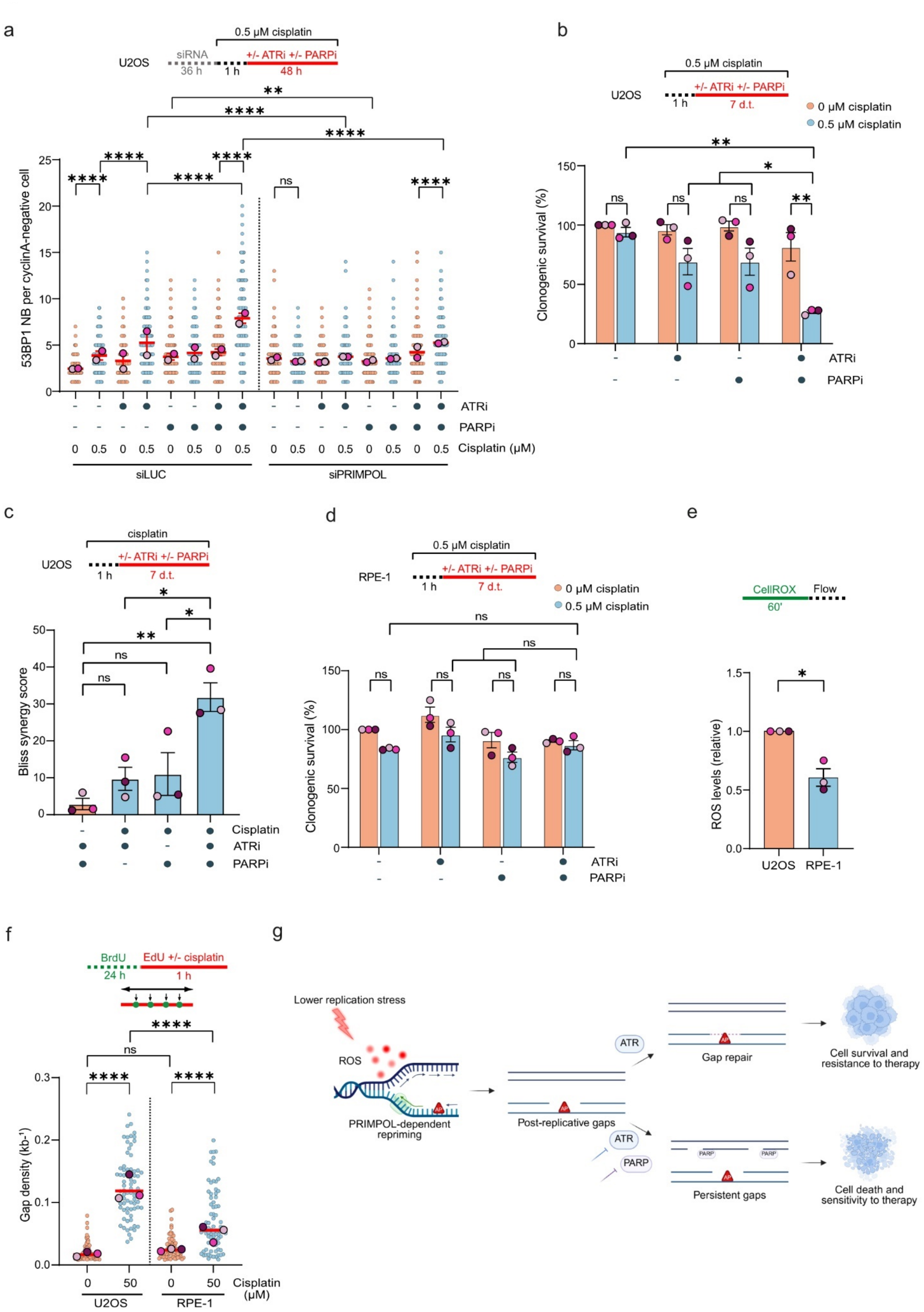
Co-inhibition of ATR and PARP leads to viability loss following exposure to low cisplatin dose in cancer cells. **a.** Top, scheme of G1-specific 53BP1 nuclear bodies experiment. U2OS cells transfected with siRNA control (siLUC) or siRNA targeting PRIMPOL (siPRIMPOL) were treated with 0.5 µM cisplatin with or without 250 nM VE-821 (ATRi) and/or 100 nM olaparib (PARPi) for 48 h. Bottom, dot plot and mean of 53BP1 bodies in cyclin A-negative cells. (n=2, large dots represent the mean values of each biological replicate). *p<0.05; ****p<0.0001. **b.** Clonogenic assay in U2OS cells exposed to a chronic dose of 0.5 µM cisplatin co-treated or not with 250 nM VE-821 (ATRi) and/or 100 nM of olaparib (PARPi) (n=3) Results are represented as percentage relative to the untreated control. ns, non-significant; **p <0.01, ****p<0.0001. **c.** Bliss synergy score between cisplatin, VE-821 (ATRi) and/or olaparib (PARPi) treatments. (n=3) ns, non-significant; *p<0.05, **p<0.01. **d.** Clonogenic assay in RPE-1 cells exposed to a chronic dose of 0.5 µM cisplatin co-treated or not with 250 nM VE-821 (ATRi) and/or 100 nM of olaparib (PARPi) (n=3) Results are represented as percentage relative to the untreated control. ns, non-significant. **e.** Top, scheme of ROS detection by CellROX green. Bottom, means +/-s.e.m. of basal ROS levels in U2OS cells and RPE-1 cells (relative to U2OS). (n=3; large dots represent the mean values of each biological replicate) ns, non-significant; *p<0.05; ^∗∗^p<0.01. Bottom right, representative flow cytometry histograms. **f.** Top, scheme of the SMAG assay in U2OS cells and RPE-1 cells treated with 0 or 50 µM cisplatin. Bottom, dot plot and median of gap density. (n=3, large dots represent the median values of each biological replicate) ns, non-significant; ****p<0.0001. **g.** Proposed model: Under low replication stress, an increase of ROS levels leads to abasic (AP) sites formation triggering repriming by PRIMPOL. Concomitant induction of further gaps by PARP inhibition and targeting of gap repair by ATR inhibition results in genome instability and cell death.

Next, we investigated how this combination treatment impacts cell viability by performing clonogenic assays in U2OS cells treated chronically with 0.5 µM cisplatin, 250 nM ATRi VE-821 and 100 nM Olaparib, doses that have no detectable impact on cell viability alone (Fig. 6b and Extended Data Fig. 6b). Two by two combinations of these drugs reduced cell viability to 90-75%, but combination of all three drugs strikingly impacted cell viability, decreasing it to 30% (Fig. 6b and Extended Data Fig. 6b). We calculated the synergy score using the Bliss method on SynergyFinder+^68^ and found that ATRi and Olaparib were synergistic with a score of 2.98, as previously reported^16^. Combining cisplatin with either ATRi or Olaparib displayed a stronger synergy (synergy score of 10), whereas combining the three drugs drastically increased the synergistic score to 30 in average (Fig. 6c). Strikingly, such synergistic effect was not observed in the non-cancerous cell line RPE-1 (Fig. 6d and Extended Data Fig. 6c). As RPE-1 cells display lower basal levels of ROS compared to U2OS cells (Fig. 6e)^60^, we reasoned that a cisplatin treatment triggering ROS-mediated gaps would induce less gaps in RPE-1 cells. Accordingly, by SMAG assay, acute treatment with 50 µM cisplatin for 1 h induced a 50% lower gap density in RPE-1 cells compared to U2OS cells (Fig. 6f and Extended Data Fig. 6d). Altogether, these data suggest that combining ATR inhibition with PARP inhibition sensitizes cancers cells with heightened ROS basal levels to low doses of cisplatin (Fig. 6g).

## Discussion

### Repriming by PRIMPOL, predominant responder to low replication stress

The determinants of DDT pathway “choice” during the response to RS have been intensively investigated the past decade. In the emerged model, replication forks primarily reverse in response to a broad range of replication stress-inducing agents, while repriming acts mostly as a back-up mechanism when forks cannot reverse, or when PRIMPOL is up-regulated or hyper-active^8,14,18,20–22^. In agreement, we found that exposure to DNA-damaging agents leads to fork slowing or nascent DNA degradation in BRCA1-deficient cells in a fork reversal-dependent manner (Fig. 1a,b, Fig. 2c,f and Extended Data Fig. 1 b)^7,33–35,41^. By contrast, we demonstrate herein that upon lower doses of the same agents, forks do not significantly slow down nor suffer degradation (Fig. 1a,b and Extended Data Fig. 1 b). Instead, they accumulate post-replicative gaps likely on the leading strand that are mediated by PRIMPOL-dependent repriming (Fig. 1, Fig. 2 and Extended Data Fig. 2). Importantly, gap accumulation in these settings was observed in both BRCA1-proficient and deficient cells (Fig. 1b). This sharply diverges from previous reports showing gap accumulation upon low HU doses specifically in BRCA-deficient cells^36–38^. Our findings thus reveal a new framework for PRIMPOL-mediated repriming in the response to replication stress. We propose that under low RS, repriming is predominantly engaged, promoting timely leading strand restart, thereby ensuring virtually unperturbed replication forks progression.

### PRIMPOL bypasses abasic sites induced by ROS under low replication stress

In this study, we collected evidence pointing to ROS as the triggers of repriming by PRIMPOL under low RS induced by cisplatin, UV-C and IR. Accordingly, cell treatment with these agents induced a slight increase in ROS levels (Fig. 3a,b and Extended Data Fig. 3c). This idea is supported by our findings that the modulation of ROS levels through the increase of antioxidant capacity with NAC treatment or inhibition of glutathione synthesis, a critical intracellular anti-oxidant, regulates PRIMPOL-mediated gaps accumulation (Fig. 3b,c,d,g,h). Oxidative stress has previously been linked to post-replicative gap accumulation under hypoxia^52^. Specifically, sustained hypoxia triggers a ROS-induced metabolic rewiring after 3 days that culminate in the accumulation of unrepaired gaps^52^. In our present study, PRIMPOL recruitment and post-replicative gaps are readily detected after 1 h treatment, pointing to a distinct mechanism involving timely repriming by PRIMPOL and gaps generation. Our work thus shows a central role of repriming by PRIMPOL in the early response to ROS at replication forks.

By combining our novel SMAG approach with the APE-1 DNA fiber assay^24^, we found that gaps induced under low RS contain ROS-mediated abasic sites (Fig. 3c,d). These observations suggest that enhanced ROS levels lead to the accumulation of abasic sites that are bypassed by PRIMPOL-mediated repriming. Supporting this notion, a growing body of evidence point to abasic sites being primarily tolerated by repriming in cells, in particular in HR-deficient backgrounds^16,23,24^. In this context, both the type and the load of DNA damage could be key determinants of pathway choice. Indeed, at lower doses of DNA-damaging agents, while the accumulation of abasic sites could trigger repriming in a timely fashion, crosslinks caused by UV-C or cisplatin might not be frequent enough to induce fork reversal and slowing^8,9,40^. Of note, abasic sites can be directly induced by ROS^69,70^ as well as be byproducts of DNA glycosylases activity at modified bases^16,23,24^. Further investigations are warranted to determine the origins of abasic sites in this context.

Interestingly, elevated ROS levels were shown to induce replication fork reversal and slowing^32,52,61^. The underlying mechanism involves R-loop formation, inhibition of replicative polymerases through oxidation of their iron-sulfur clusters, and dissociation of the TIMELESS-TIPIN complex from the replisome^32,52,61^. In our study, we found that low levels of ROS promote post-replicative gaps with no detectable fork slowing, whereas increased ROS levels triggers fork slowing mediated by reversal. Therefore, we propose that ROS have differential impacts on DNA replication according to their intracellular levels.

### Temporarily distinct modes of repriming activation

We found that repriming triggered under low RS is independent of ATR activity and PRIMPOL phosphorylation at its Ser255 (Fig. 4a,b,c). Although repriming was previously shown to be activated upon PRIMPOL phosphorylation by the ATR/CHK1 pathway^22,26^, similar observations have been reported in cells treated with UV-C or expressing APOBEC3A^10,16^. We speculate that, under low RS, a limited replication fork uncoupling followed by RPA binding to the chromatin is sufficient to trigger timely PRIMPOL recruitment to damaged leading strands and promote repriming, as shown *in vitro*^55^. In line with this idea, our PLA data showed that PRIMPOL is recruited to chromatin under low RS (Fig. 2a). Nevertheless, we cannot exclude that PRIMPOL may be post-translationally modified under low RS by other modifying enzymes than ATR/CHK1. In any case, timely activity of PRIMPOL would restrain fork uncoupling and consequent ssDNA accumulation at fork junctions, ATR activation and fork reversal^8,9^.

Strikingly, we observed that repriming is also triggered after fork reversal upon a higher cisplatin dose (Fig. 4d,e). This late repriming activation was detected 3 h after initial fork reversal, a timepoint in which reversed forks were previously shown to have restarted^62^. We speculate that repriming activation after reversal promotes the restart of reversed forks. An eventual cooperation between fork reversal and repriming could reconcile apparent discrepant reports on both mechanisms being active in response to the same type of insult^8–10,27,71^. Supporting this notion, a recent study showed that fork reversal and repriming by PRIMPOL are both active upon expression of APOBEC3A^16^. Interestingly, repriming activation after fork reversal is mediated by PRIMPOL phosphorylation at its Ser255 and ATR activity (Fig. 4d,e). We propose that upon higher levels of RS, ATR activation first induces global fork reversal and slowing (Fig. 2c,f, Fig. 4a,b and Extended data Fig. 4d)^9^ and then triggers fork reversal restart by repriming through PRIMPOL phosphorylation and activation (Fig. 4d,e). Further investigations are required to validate this tantalizing model.

Combined, our observations unravel two temporarily distinct modes of repriming activation: 1) an early mode that takes place in response to low RS independently of ATR activity, and ensures timely fork progression, and 2) a late mode activated downstream of fork reversal in response to higher RS upon PRIMPOL phosphorylation by ATR, presumably promoting the restart of reversed forks.

### Exploiting gaps to sensitize cancer cells with heightened basal ROS levels to low doses of cancer therapeutics

Gaps are increasingly recognized as a therapeutic vulnerability in cancer^15,72^. In particular, targeting gap repair is emerging as a novel approach to sensitize cancer cells displaying increased PRIMPOL-dependent gaps^14–16,23,24,63^. Accordingly, we found that ATR inhibition impairs filling of PRIMPOL-dependent gaps induced by cisplatin while increasing genome instability and cell sensitivity (Fig. 5b and Fig. 6a,b,c). These data agree with recent reports showing an involvement of ATR in promoting gap filling^16,27^, and provide a novel mechanistic insight for the well-known synergistic effect of cisplatin and ATR inhibition^73^. Interestingly, ATR inhibition does not completely suppress gap filling (Fig. 5b), suggesting that ATR-independent mechanisms also facilitate the repair of PRIMPOL-mediated gaps.

The SMAG technique revealed that under low RS, cisplatin induces PRIMPOL-dependent gaps mainly on the leading strand (Fig. 1e, Fig. 2b). By contrast, Olaparib treatment leads mostly to PRIMPOL-independent gaps, presumably on the lagging strand, due to its disruptive impact on the ligation of Okazaki fragments (Fig. 5b), as recently proposed^65,66^. Combined with ATR inhibition, treatment with Olaparib and cisplatin causes a high number of persistent gaps on both strands (Fig. 5b). Strikingly, this combination also generates shorter fibers with no detectable gaps by SMAG assay (Fig. 5c). It is plausible that the persistence of unrepaired gaps renders DNA prone to breakage causing the observed fragmented DNA fibers. In agreement, recent work has shown that disruption of gap filling induces double-strand breaks^14,16,25^. Moreover, ATR and PARP co-inhibition upon a chronic treatment with a low cisplatin dose induced a significant build-up of genome instability and cancer cells death in a synergistic manner (Fig. 6a,b,c).

Strikingly, the synergistic effect between low doses of cisplatin, ATRi and Olaparib observed in U2OS cells could not be recapitulated in the non-cancerous RPE-1 cells (Fig. 6d). RPE-1 cells display lower basal levels of ROS and exhibit about half numbers of gaps compared to U2OS cells in response to cisplatin (Fig. 6e,f). These observations suggest that a certain threshold of ROS levels must be attained to trigger PRIMPOL-mediated repriming and gap accumulation. As cancer cells typically display higher basal levels of ROS compared to normal cells^74^, these findings open the possibility that ROS-inducing therapeutics may be exploited at a therapeutic window that triggers gap accumulation predominantly in cancer cells. In this case, gap filling inhibition as suggested above would mainly impact cancer cells.

In conclusion, our work unravels a key role of repriming by PRIMPOL in promoting replication fork progression under low RS. As repriming generates post-replicative gaps, combination therapy leading to persistent gaps revealed a compelling approach to sensitize cells to doses of anti-cancer agents inducing low RS. Importantly, we found that repriming activation upon low RS is triggered by an increase in ROS levels, creating a possible window of opportunity to use this strategy to target cancer cells displaying high basal levels of ROS. In future studies, it will be important to determine whether this approach can be translated into more clinically relevant models.

## Acknowledgments

We thank members of Quinet, Campalans and Shiotani labs as well as P. Pasero for helpful discussions; A. Vindigni, A. D’Andrea, R. Ceccaldi, K. Somyajit for providing cells lines; C. F. M. Menck for gifting photolyases; V. Costanzo for valuable advice on the detection of abasic sites using the AA3; S. Tricot for building the UV system and developing the macro for IF analysis; UMR008/DRCM CiGEx, PICCEL, Microscopy, Irradiation and Flow Cytometry Facilities for technical support; V. Gottifredi, B. Soares and E. Coic for critical reading of the manuscript. T.J. was supported by scholarships from CEA-CFR and La Ligue Nationale Contre le Cancer. J.K.S. was supported by the Fondation ARC pour la recherche sur le cancer. B.S. was supported by the Princess Takamatsu Cancer Research Fund (24-25612) and JSPS KAKENHI (22H03745 and 23K24999), CCMG was supported by Fundação de Pesquisa do Estado de Minas Gerais (APQ-04126-23). This work was supported by a startup package from UMR008/DRCM/IBFJ, grants from ANR (ANR-20-IDEES-0002 and ANR-25-CE12-4452) and ATIP-Avenir (project #C23002LS) to A.Q. and from EDF to A.Q. and J.L. Illustrations were created with BioRender.com.

## Author contribution

T.J. designed and performed the majority of the experiments and data analysis, and prepared the figures. G.Pinna and M.V. performed the clonogenic assays. J.K.S performed the experiments with photolyases. S.E. performed the proximity ligation assays under the supervision of B.S. C.C.M.G. performed the glutathione detection experiments. G.Piton and D.B. developed plasmids and lentiviruses. A.C. provided critical reagents. J.L. performed ROS analyses. A.Q. conceptualized and supervised the study. A.Q. wrote the manuscript with the assistance of T.J and input from all authors.

## Methods

### Cell lines and cell culture

The human osteosarcoma U2OS cells and the PRIMPOL knock-out (KO) U2OS cells^20^ were kindly provided by Alessandro Vindigni (Washington University in Saint Louis, USA). The U2OS pHyPer-NLS^52^ were kindly provided by Kumar Somyajit (University of Southern Denmark). U2OS were grown in DMEM GlutaMAX™ (31966021, Gibco) media supplemented with 10% FBS (10270106, Thermo Fisher Scientific), 100 U/mL penicillin, 100 U/mL streptomycin (P4333, Sigma) at 37°C, 5% CO_2_.

The BRCA1 mutant ovarian cancer cells UWB1.289 and their complemented derivative expressing wild-type BRCA1, UWB1.289+BRCA1, generously provided by Alessandro Vindigni, were cultivated in 50% RPMI media, 50% MEGM BulletKit (Lonza CC-3150) supplemented with 3% FBS, 100 U/mL penicillin, and 100 μg/mL streptomycin at 37°C, 5% CO_2_. For the culture of UW+BRCA1 cells, 400 μg/mL of G418 (G8168, Millipore Sigma) was added to the media^35,75^.

The RPE-1 TP53 KO (referred to here as RPE-1) and RPE-1 TP53/BRCA1 double KO (referred to here as RPE-1 BRCA1 KO) cells^36^ were kindly gifted by Raphael Ceccaldi (Institut Curie, France) and Alan D. D’Andrea (Harvard Medical School, USA) and were cultivated in DMEM/F-12, GlutaMAX™ (11559726, Gibco) supplemented with 10% FBS, 100 U/mL penicillin, 100 U/mL streptomycin at 37°C, 5% CO_2_.

Cells were regularly tested for mycoplasma contamination and were tested negative using the MycoAlert® Mycoplasma Detection Kit (LT07-418, Lonza).

### Cell lines generation

To generate RPE-1 BRCA1 KO cell lines stably expressing doxycycline-inducible PRIMPOL-myc constructs, lentiviruses were produced upon co-transfection of HEK293 cells with pCMV-VSV-G (Addgene #8454) and pCMVΔR8.91^76^ and the following plasmids: pCSIV-Dox-Puro PrimPol (WT)-MYC-DDK (carrying wild-type PRIMPOL), pCSIV-Dox-Puro PrimPol (CH)-MYC-DDK (carrying a primase-dead C419G/H426Y PRIMPOL mutant) or pCSIV-Dox-Puro PrimPol (S255A)-MYC-DDK (carrying a non-phosphorylatable S255A PRIMPOL mutant)^26^. The virus supernatant was centrifuged at 83,000 g for 90 min at 4°C, resuspended in PBS and stored at −80°C. RPE-1 BRCA1 KO cells were transduced with concentrated virus and transduced cells were selected with 20 mg/ml puromycin (P4512, Millipore Sigma) in cell culture media for 3 days.

To generate U2OS cells stably expressing CPD-photolyase or 6-4PP-photolyase, lentiviruses were produced upon co-transfection of HEK293 cells with pCMV-VSV-G (Addgene #8454) and pCMVΔR8.91^76^ and the following vectors: pCDH-PtCPD-1-532-E52K-T434M-Puro (carrying CPD-photolyase), pCDH-At6-4-1-556-Puro (carrying 6-4PP-photolyase) or pCDH-Puro (empty vector). Detailed description of the cloning of these vectors from original vectors kindly gifted by Carlos F. M. Menck (University of São Paulo)^40^ can be found in Supplemental information. Lentivirus were produced as described above and transduced U2OS cells were selected with 4 mg/ml puromycin in cell culture media for 3 days.

### Gene silencing with siRNA and plasmids expression

Transient gene depletions were carried out using the Lipofectamine RNAiMax transfection reagent (13778075, Thermo Fisher Scientific), according to the manufacturer’s instructions. Custom-made siRNA were synthesized by Eurofins with dTdT overhangs and 5’ phosphate on antisense strand and used at a final concentration of 25 nM for 24-48 h: Negative control for luciferase siLUC (5′CGUACGCGGAAUACUUCGA-3′), siPRIMPOL for PRIMPOL (5’-GAGGAAACCGUUGUCCUCAGUGUAU-3’)^17^, siSMARCAL1 for SMARCAL1 (5’-GAAUCUCACUUCCUCAAAA-3’)^14^ and siBRCA1 for BRCA1 (5’-CUAGAAAUCUGUUGCUAUG-3’)^23^.

For Proximity Ligation Assay (PLA): the following silencer select siRNA from Ambion were used at final concentration of 5 nM for 24 h: Negative control siCT (Silencer™ Select Negative Control, 4390843, Ambion) and siPP-UTR targeting the 3’-UTR of PRIMPOL (custom, sense 5’-GUCUGUGAGAUUUGAUAAAtt-3’ antisense: 5’-UUUAUCAAAUCUCACAGACau-3’)^26^.

For complementation assays, the following silencer select siRNAs from Ambion were used at final concentration of 1 nM for 48 h: Negative control siCT (Silencer™ Select Negative Control, 4390843, Ambion) and siPP-UTR targeting the 3’-UTR of PRIMPOL (custom, sense 5’-GUCUGUGAGAUUUGAUAAAtt-3’ antisense: 5’-UUUAUCAAAUCUCACAGACau-3’)^26^.

The induction of WT PRIMPOL-myc, CH PRIMPOL-myc and S255A PRIMPOL-myc in doxycycline-inducible RPE-1 cells was carried out by adding 1 μg/mL doxycycline (D9891, Millipore Sigma) to the cell growth media for 24 h the day after siRNA transfection.

### Drugs and cell treatments

Cisplatin (P4394, Millipore Sigma) was dissolved in 10X PBS at a 5 mM concentration stock. Prior to use, aliquots were warmed at 60°C for 10 min and diluted in growth media to 50 µM and 150 µM final concentrations for 1 h at 37°C, 5% CO_2_ for DNA fiber assays. For G1-specific 53BP1 nuclear body and clonogenic assays, 0.5 µM of cisplatin was added chronically for 48 h.

For UV-C irradiation, cells were washed with warmed (37°C) PBS and then exposed to a UV-C lamp (UVP XX-15 UV Bench Lamp 254 nm, UVP 95-0042-09, Fisher Scientific). The rate of UV-C was monitored with a radiometer (97-0015-02, UVP) and a sensor for 254 nm wavelength (UVX-25 Sensor, 97-0016-01, UVP), and cells were exposed to UV-C radiation for the time correspondent to a final dose of 5 J/m^2^ or 20 J/m^2^. Unirradiated cells were kept without medium for the same time as their irradiated counterparts.

For ionizing radiation, cells were washed with warmed (37°C) PBS and then exposed to radiation using ^137^Césium radiator (GSR D1, Gamma-Medical Service). This self-shielded device irradiates with four sources of 137Cs, with a total activity around 180.28 TBq (measured in March 2014). Prior to irradiation, dosimetry was performed. A cylindrical ionizing chamber 31,010 by PTW was used as the recommendation of the AAPM’S TG-61. This ionizing chamber has a cavity of 0.125 cm3 calibrated in 137Cs air kerma free in air at the PTB reference facility number 1904442. The polarity and the ion recombination were measured for this 137Cs source. Each measurement was corrected by the KTP factor to take the variation of temperature and atmospheric pressure into account. Cells were exposed at a rate of 0.97 Gray/min for 41 seconds for a final dose of 0.5 Gray (Gy) or at a rate of 2.5 Gy/min for 45 seconds for a final dose of 2 Gy.

The ATR inhibitor VE-821 (S8007, Selleckchem) was dissolved in DMSO at a 10 mM concentration stock and dissolved in cell growth media to a final concentration of 62.5 nM for fiber assays and 250 nM for G1-specific 53BP1 nuclear body assay. The ATR inhibitor VE-822 (Berzosertib, HY-13902, MedChemExpress) was dissolved in DMSO at a 2 mM concentration stock and dissolved in cell growth media to a final concentration of 1 µM. The CDC7 inhibitor XL413 (S7547, Selleckchem) was dissolved in DMSO at a 10 mM concentration stock and dissolved in cell growth media to a final concentration of 10 µM. The PARP inhibitor Olaparib (AZD2281, Selleckchem) was dissolved in DMSO at a 10 mM concentration stock and dissolved in cell growth media to a final concentration of 10 µM for fiber assay and 100 nM for G1-specific 53BP1 nuclear body assay. The L-Buthionine-sulfoximine BSO (B2515, Merck) was dissolved in water at a 10 mM concentration stock and dissolved in cell growth media to a final concentration of 10 µM. The N-acetyl cystein (NAC) (A9165, Thermo Fisher Scientific) was dissolved prior to use in water at a 100 mM concentration stock, then immediately dissolved in cell growth media to a final concentration of 1 mM. In the absence of treatment, cells were incubated with the corresponding solvent in fresh media during the indicated time. The FEN1 inhibitor (HY-123834, MedChemExpress) was dissolved in DMSO at a 10 mM stock concentration stock and dissolved in cell growth media to a final concentration of 10 µM.

### DNA fiber and S1 nuclease DNA fiber assays

Standard DNA fiber assay was performed as previously described^39,40^ with minor modifications. Briefly, exponentially growing cells were pulse-labeled with 30 µM CldU (5-Chloro-2’-deoxyuridine, C6891, Millipore Sigma) for 20 min, washed twice with PBS, then pulse-labeled with 250 µM IdU (5-Iodo-2’-deoxyuridine, I7125, Millipore Sigma) for 1 h. Cells were trypsinized, pelleted at ~300 x g for 5 min at 4°C, and resuspended in PBS for a final concentration of 1,500 cells/μl.

DNA fiber spreading with the ssDNA-specific S1 nuclease was performed as previously described^39,40^ with minor modifications. Briefly, exponentially growing cells were pulse-labeled with 30 µM CldU for 20 min, washed twice with PBS, then pulse-labeled with 250 µM IdU for 1 h. Cells were then permeabilized with CSK100 (100 mM NaCl, 10 mM MOPS pH 7.2, 3 mM MgCl_2_, 300 mM sucrose, 0.5% Triton X-100) for 3 min at room temperature (R.T)., incubated in S1 buffer (30 mM Sodium Acetate, 10 mM Zinc Acetate, 5% Glycerol, 50 mM NaCl, pH 4.6) with or without 20 U/mL S1 nuclease (18001016, Thermo Fisher Scientific) for 30 min at 37°C. Next, nuclei were scraped in PBS+0.1% BSA, pelleted at 4600 g for 5 min at 4°C, and resuspended in PBS for a final concentration of 1,500 cells/μl. 3 µL of nuclei suspension were lysed with 7 µL of Lysis Buffer (200 mM Tris-HCl pH 7.5, 50 mM EDTA, 0.5% SDS) on a positively charged glass slide for 3 min at R.T. Slides were then tilted at a 20-40° angle to spread DNA. After air drying, DNA was fixed with freshly prepared Methanol 3:1 Acetic Acid for 5 min, air dried for 30 min, and stored at 4°C for at least overnight.

For immuno-staining of DNA fibers, DNA was denatured with 2.5 M HCl for 1 h at room temperature (R.T). Slides were then blocked with 5% BSA at 37°C for 1 h and incubated with mouse anti-BrdU (1/250, 347580, BD Biosciences) and rat anti-BrdU (1/100, ab6326, abcam) for 1 h at 37°C in a humid chamber. Slides were then washed 3 times with PBS-0.1%Tween-20 and incubated with anti-mouse Alexa Fluor 594 (1/500, A21125, Thermo Fisher Scientific) and anti-rat Alexa Fluor 488 (1/300, A11006, Thermo Fisher Scientific) for 1 h at R.T in a humid chamber. After 3 washes with PBS, DNA was fixed with 4% Formaldehyde for 10 min at R.T., washed 3 times with PBS and 3 times with PBS-0.1%Tween-20. Finally, slides were mounted with Prolong Gold Antifade Reagent (P36930, Thermo Fisher Scientific). Images were acquired with Leica Application Suite X software using SP8 confocal microscope (Leica) with a 63x with oil immersion objective. Around 25 images were taken throughout the entire slide.

At least 125-150 individual fibers were scored per dataset using ImageJ (NIH). Experiments were performed 2 or 3 times independently and results are represented as merged data from independent and reproducible experiments. Only DNA fiber tracts where the beginning and end of each color was unambiguously defined were considered in the analysis. For all the DNA fiber experiments, we measured both IdU and CldU tracts only on forks characterized by contiguous IdU-CldU signals (*i.e*., progressing replication forks). The length of each tract was measured manually using the segmented line tool on ImageJ software (NIH). For origin firing experiments, fibers with only IdU or CldU with IdU on both sides were counted and percentages were calculated by normalizing to the number of all fibers.

Treatments with Cisplatin, FEN1 inhibitor, ATR inhibitors, NAC and BSO were performed concomitantly with IdU incubation for 1 h.

For UV-C experiments, cells incubated with CldU were washed twice with PBS, exposed to UV-C then incubated for 1 h with IdU.

Photoreactivation experiments in cells expressing photolyases were performed as described^40^. Briefly, after UV-C exposure, cells were incubated with IdU in PBS supplemented with 890 mM CaCl_2_ and 500 mM MgCl_2_ and 5% FBS and placed on a negatoscope with 2 vertical 15 W daylight lamps (13016HBG, Hexamed Materiel Medical) for 1 h at room temperature.

For ionizing radiation experiments, cells were first exposed to radiation then incubated with analogs as described above.

### Single Molecule Analysis of Gaps (SMAG) assay

Exponentially growing cells were pulse-labelled with 5-bromo-2′-désoxyuridine BrdU (B5002-250MG, Millipore Sigma) for 24 h to label parental DNA, then washed twice with PBS, and pulse-labelled with EdU (A10044, ThermoFisher Scientific) for 1 h to label nascent DNA.

Treatments with cisplatin, FEN1 inhibitor, ATR inhibitor and NAC were performed concomitantly with EdU incubation for 1 h. For UV-C experiments, cells were exposed to UV-C immediately prior to EdU incubation. Cells were then trypsinized, pelleted at ~300 x g for 5 min at 4°C, and resuspended in PBS for a final concentration of 1,500 cells/μl. 3 µL of nuclei suspension were lysed with 7 µL of Lysis Buffer (200 mM Tris-HCl pH 7.5, 50 mM EDTA, 0.5% SDS) on a positively charged glass slide for 3 minutes at R.T. Slides were then tilted at a 20-40° angle to spread DNA. After air drying, DNA was fixed with 100 % Methanol for 5 min, and stored at 4°C for at least overnight.

For SMAG experiments with the S1 nuclease, after EdU incubation, cells were permeabilized with CSK100 (100 mM NaCl, 10 mM MOPS pH 7.2, 3 mM MgCl_2_, 300 mM sucrose, 0.5% Triton X-100) for 3 min at R.T., incubated in S1 buffer (30 mM Sodium Acetate, 10 mM Zinc Acetate, 5% Glycerol, 50 mM NaCl, pH 4.6) with or without 20 U/mL S1 nuclease (18001016, Thermofisher Scientific) for 30 min at 37°C. Next nuclei were scraped in PBS+0.1% BSA, pelleted at 4600 g for 5 min at 4°C and resuspended in PBS for a final concentration of 1,500 cells/μl.

SMAG with the APE-1 nuclease assay was essentially performed as the S1 nuclease SMAG assay with minor modifications for the use of the APE-1 nuclease^24^. Briefly, after EdU incubation, cells were permeabilized with CSK100 for 3 min at R.T., incubated in APE-1 buffer (50 mM Tris-HCl pH 8, 5 mM MgCl_2_, 50 mM KCl, 5% glycerol) with or without 3 U/mL of recombinant human APE-1 nuclease (M0282, NEB) for 30 min at 37°C. Next, nuclei were scraped in PBS+0.1% BSA, pelleted at 4600 g for 5 min at 4°C and resuspended in PBS for a final concentration of 1,500 cells/μl.

For gap repair analyses using SMAG, after pulse-labelling with EdU, cells were incubated with fresh medium with or without 62.5 nM of ATR inhibitor (VE-821) and/or 10 µM of PARP inhibitor (olaparib) for 16 h. Cells were trypsinized, pelleted at ~300 x g for 5 min at 4°C, and resuspended in PBS for a final concentration of 1,500 cells/μl.

Immuno-staining of DNA fibers in the SMAG assay was done under non-denaturing condition. Images were acquired with Leica Application Suite X software using SP8 confocal microscope (Leica) with a 63x with oil immersion objective.

With this technique, two types of DNA fibers are identified: 1-EdU fibers with post-replicative ssDNA gaps; *i.e*. EdU fibers in red displaying internal BrdU dots in green as shown in representative pictures (Figure 1D). ssDNA gap density is calculated by dividing the number of internal BrdU dots (post-replicative ssDNA gaps) by the length of the corresponding EdU fiber in kilobase (kb). EdU length is measured on ImageJ software (NIH) using the segmented tool. EdU lengths are then converted from µm to kilobases (1 µm = 2.59 kilobases)^77^. The number of BrdU dots in the corresponding fiber is counted using unbiased ImageJ plotting intensity analysis. Specifically, the intensity of each green BrdU dot is plotted, and only those reaching the set threshold are scored. Only EdU fibers displaying at least 1 internal ssDNA gap are scored. BrdU dots at the extremities of the EdU fibers likely correspond to ssDNA at fork junctions and are therefore excluded from these analyses. At least 20 individual fibers were scored per dataset. 2-EdU fibers without gaps; *i.e.* EdU fibers not displaying any detectable BrdU dots. The EdU length is measured as described previously. Here, we measure around 100 EdU fibers without gaps per dataset. Experiments were performed 2 or 3 times independently and results are represented as averages and merged data from independent experiments.

### Western Blot

Western Blot analysis was done as described^20^. Briefly, total protein was extracted with lysis buffer (50 mM Tris-HCl pH 7.5, 20 mM NaCl, 1 mM MgCl_2_, 0.1% SDS, 1X protease inhibitor) and benzonase (71206, Novagen) at 250 U/mL for 20 min on ice. Total protein concentration was measured using Pierce BCA protein assay kit (7758-99-8, ThermoFisher Scientific) according to the manufacturer’s instructions. 1X NuPAGE LDS sample buffer (B0007, Thermo Fisher Scientific) and 200 mM DTT (B0009, Thermo Fisher Scientific) were added and proteins were denaturated at 100°C for 5 min. 10-20 μg proteins were loaded onto a NuPAGE Novex 4%–12% Bis-Tris Gel (NP0322BOX, Thermo Fisher Scientific) and run with 1X NuPAGE MES SDS Running buffer (B0002, Thermo Fisher Scientific). Proteins were transferred onto a 0.45 μm pore nitrocellulose membrane (10600002, GE Healthcare Life Sciences) in 1X Tris/Glycine Buffer (T4904, Merck) and 20% Methanol at constant 400 mA for 45 min. Membranes were blocked with EveryBlot Blocking Buffer (12010020, Biorad) for 15 min at R.T. The following primary antibodies were used overnight at 4°C: PRIMPOL (1/2000, 29824-1-AP, Proteintech), SMARCAL1 (1/300, sc-376377, Santa cruz), GAPDH (1/20,000, ab181602, Abcam).

Secondary antibodies anti-rabbit (1/10,000, D20803-10, LI-COR) and anti-mouse (1/10,000, R-05061-250, Advansta) were used for 1 h at R.T. and proteins were detected with the iBright FL1500 imaging system and software (A44241, Thermo Fisher Scientific). For phosphorylated proteins, the following primary antibodies were used overnight at 4°C: p-CHK1 Ser345 (1/1,000, 2348, Cell Signaling), CHK1 (1/500, sc-8408, Santa Cruz), RPA (1/5,000, ab2175, Abcam), p-RPA Ser33 (1/5,000, A300-246A, Bethyl). Secondary antibodies anti-rabbit (1/20,000, 827-08365, LI-COR) and anti-mouse (1/20,000, 926-68170, LI-COR) were used for 1 h at R.T. Signals were detected and quantified using unbiaised analysis on the Empiria studio software.

### Immunofluorescence

Exponentially growing cells plated on coverslips were pulse-labelled with EdU for 15 min, washed twice with PBS and exposed either to UV-C or to cisplatin then incubated with fresh medium for 1 h in the cell incubator. Soluble proteins were then pre-extracted with CSK100 (100 mM NaCl, 10 mM MOPS pH 7.2, 3 mM MgCl_2_, 300 mM sucrose, 0.5% Triton X-100) for 5 min on ice, washed carefully twice with cold PBS on ice and fixed with 4% paraformaldehyde for 10 min at R.T. Cells were then washed twice with PBS before permeabilization with 0.5% Triton X-100 for 10 min at R.T. Following permeabilization, coverslips were washed 3 times with PBS and incubated with EdU Click iT reaction (100 mM Tris-HCl pH 8.5, 1 mM CuSO4, 100 mM Ascorbic acid (prepared fresh), 30 µM 647 Fluorescent azide in PBS) for 30 min at R.T. in the dark. Coverslips were then washed 3 times in PBS, blocked in 5% BSA with 0.05% Tween 20 in PBS (T-BSA) for 1 h at R.T and incubated with the following primary antibody: RPA (1/1,000, ab2175, abcam) in T-BSA for 2 h at R.T. Coverslips were then washed 3 times in PBS before incubation with secondary antibody anti-mouse Alexa Fluor 594 (1/1,000, A11005, Thermo Fisher Scientific) for 1 h at R.T. in the dark in T-BSA. Cells were washed 3 times in PBS, incubated with 0.05 μg/mL DAPI in PBS for 10 min at R.T., washed again 3 times in PBS, and then mounted onto a glass slide with ProLong Gold Antifade Reagent (P36930, Thermo Fisher Scientific). Images were acquired with Leica Application Suite X software using SP8 confocal microscope (Leica) with a 63x with oil immersion objective and 150 S-phase cells were quantified using a macro on ImageJ (NIH). Experiments were performed 2 or 3 times independently and results are represented as averages and merged data from independent experiments.

For local UV-C damage and photoreactivation, exponentially growing cells plated on coverslips are covered with micropore filters (TMTP01300, Millipore) and exposed to 100 J/m^2^ of UV-C. Micropore filters were removed with PBS then cells were incubated in PBS supplemented with 890 mM CaCl_2_ and 500 mM MgCl_2_ and placed on a negatoscope with 2 vertical 15 W daylight lamps (13016HBG, Hexamed Materiel Medical) for 1 h at room temperature. Cells are then fixed with 4% paraformaldehyde for 10 min at R.T, washed twice with PBS before permeabilization with 0.5% Triton X-100 for 10 min at R.T. Following permeabilization, coverslips were washed 3 times with PBS and DNA was denaturated with 2 M HCl at 37°C for 10 min. Coverslips were then washed 3 times with PBS and blocked in 5% BSA with 0.05% Tween 20 in PBS (T-BSA) for 1 h at R.T. Cells were incubated with the following primary antibodies: 6-4PP (1/200, Clone 64M-2, NMDND002, Cosmo Bio Co.) and CPD (1/200, Clone TDM-2, NMDND001, Cosmo Bio Co) in T-BSA for 2 h at R.T. Coverslips were then washed 3 times with PBS and incubated with anti-mouse IgG Alexa Fluor 488 (H+L) (1/1000, A11017, Thermo Fisher Scientific) in T-BSA for 1 h at R.T. Cells were washed 3 times in PBS, incubated with 0.05 μg/mL DAPI in PBS for 10 min at R.T., washed again 3 times in PBS, and then mounted onto a glass slide with ProLong Gold Antifade Reagent (P36930, Thermo Fisher Scientific). Experiments were performed 2 or 3 times independently and results are represented as averages and merged data from independent experiments. Images were acquired with Leica Application Suite X software using SP8 confocal microscope (Leica) with a 20x objective. Quantifications were done using a macro on ImageJ (NIH).

### Proximity Ligation Assay (PLA)

Exponentially growing cells plated on coverslips were pulse-labelled with 10 μM EdU (Invitrogen, A10044) for 15 min, washed twice with PBS and treated with 50 μM Cisplatin for 1h at 37°C. Cells were then pre-extracted with CSK100 (100 mM NaCl, 10 mM MOPS pH 7.2, 3 mM MgCl2, 300 mM sucrose, 0.5% Triton X-100) for 5 min on ice, washed carefully twice with PBS and fixed with 4% paraformaldehyde for 10 min at R.T. Cells were washed twice with PBS before permeabilization with 0.5% Triton X-100 for 10 min at R.T. Following permeabilization, cells were washed 3 times with PBS and processed with Click-iT Plus EdU Alexa Fluor 488 Imaging Kit (Invitrogen, C10637) according to the manufacturer’s instructions. Cells were then washed 3 times in PBS, blocked in 5% BSA with 0.05% Tween 20 in PBS (T-BSA) for 1 h at R.T and were incubated with primary antibody at 4 °C overnight. The following primary antibodies were used: PRIMPOL (1/100, #29824-1-AP, Proteintech) and RPA32/RPA2 (1/200, #ab2175, abcam) in T-BSA. After incubation, cells were washed 3 times with PBS, PLA was performed using Duolink In Situ PLA kits (Sigma-Aldrich, DUO92001, DUO92005, DUO92008), according to the manufacturer’s protocol. Nuclei were stained with 1 µg/mL DAPI in PBS for 5 min at R.T., washed again with PBS, then slides were mounted with VECTASHIELD PLUS Antifade Mounting Medium (Vector Laboratories, H-1900). Images were acquired with a fluorescence microscope Celldiscoverer 7 (Zeiss), and 500 S-phase cells were analyzed per condition. Experiments were performed 3 times independently and results are represented as averages and merged data from independent experiments. Analyses were performed unbiasedly using Zen v2.6 software (Zeiss).

### G1-specific 53BP1 nuclear body

G1-specific 53BP1 nuclear body analyses were performed as previously described^14^. Briefly, U2OS were treated first with 0.5 µM of cisplatin for 1 h followed by a chronic treatment of 0.5 µM cisplatin, 250 nM of ATR inhibitor (VE-821) and 100 nM of PARP inhibitor (Olaparib) for 48 h. Cells were then fixed with 4% PFA for 10 min, washed three times in PBS, permeabilized with 0.5% Triton X-100 for 10 min at RT, and blocked in BSA-T (5% BSA, 0.05% Tween 20) for at least 1 h at R.T. Immunostaining was performed with rabbit anti-53BP1 antibody (1:1,000, NM100-304S, Novus Biologicals) and mouse anti-cyclin A antibody (1:100, SC-271682, Santa Cruz) in a humid chamber at 4°C overnight. Coverslips were then washed three times in PBS. Secondary antibodies anti-mouse Alexa Fluor 594 (1:1,000, A11005, Thermo Fisher Scientific) and anti-rabbit Alexa Fluor 488 (1:1,000, A11034, Thermo Fisher Scientific) were incubated with cells for 1 h at R.T. in the dark in T-BSA. Slides were again washed three times in PBS. Nuclei were stained with 0.05 μg/mL DAPI for 10 min at R.T. The slides were mounted with Prolong Gold Antifade reagent (Invitrogen, P36930). Images were acquired with Leica Application Suite X software using SP8 confocal microscope (Leica) with 40x objective, and at least 150 cyclin A-negative cells were analyzed per condition. Experiments were performed 3 times independently and results are represented as averages and merged data from independent experiments. Quantifications were done using a macro on ImageJ (NIH).

### Abasic sites detection using AA3

Exponentially growing cells plated on coverslips were incubated with the ligand AA3 (O-Prop-2-ynyl-hydroxylamine hydrochloride (sc-358695))^24,56^.AA3 was dissolved in H_2_O at a 2 M concentration stock and dissolved in cell growth media to a final concentration of 2 µM. For cisplatin treatment, AA3 was concomitantly added during the treatment with or without 1 mM of NAC for 1 hour at 37°C. For UV-C and IR exposures, AA3 was added after the exposure with or without 1 mM of NAC for 1 hour at 37°C. Cells were then permeabilized with CSK100 with 10 µg/mL RNAase on ice for 5 minutes. Cells were then fixed with 4% PFA for 10 min, washed three times in PBS and permeabilized with 0.5% Triton X-100 for 10 min at RT. AA3 detection was performed with EdU Click-iT-Alexa Fluor 647 Imaging Kit (C10340, Thermo Fisher Scientific) according to the manufacturer’s instructions for 1 h. Slides were then washed 3 times with PBS and nuclei were stained with 0.05 μg/mL DAPI for 10 min at R.T. The slides were mounted with Prolong Gold Antifade reagent (Invitrogen, P36930). Images were acquired with Leica Application Suite X software using SP8 confocal microscope (Leica) with 40x objective, and at least 150 cells were analyzed per condition. Experiments were performed 3 times independently and results are represented as averages and merged data from independent experiments. Quantifications were done using a macro on ImageJ (NIH).

### RT-qPCR

RT-qPCR was performed as previously described^14^ with minor modifications. Briefly, total RNA was extracted using the PureLink RNA mini Kit (12183018A, Thermo Fisher Scientific), cDNA was synthesized by HIGH CAPACITY cDNA RT kit (4374967, Thermo Fisher Scientific), and PCR was performed using QuantiNova SYBR Green PCR Kit (208054, Qiagen) by the StepOne1 System (Thermo Fisher Scientific), according to the manufacturers’ instructions. The following primers were used: BRCA1^20^: forward AGAAACCACCAAGGTCCAAAG, reverse GGGCCCATAGCAACAGATTT; ACTIN: forward CTCGCCTTTGCCGATCC, reverse ATGCCGGAGCCGTTGTC^20^ was used as an endogenous control. The results were calculated according to the 2-ΔΔCt methodology and are shown as relative expressions to the correspondent control.

### ROS detection

U2OS cells were incubated with 5 µM of CellROX green reagent (C10444, Thermo Fisher Scientific) for 30 min at 37°C before treatment. Cells were then exposed to UV-C (5 or 20 J/m^2^) or IR (0.5 or 2 Gy) and incubated with medium containing CellROX green reagent with or without 1 mM of NAC for 1 hour at 37°C. Cells were analyzed on a SORP LSR-II analyzer (Configuration: 488 nm, 561 nm, 405 nm, 355 nm, and 635 nm) (BD Biosciences, San Jose, CA) and analyses were performed with FlowJo v10.7.1 software (Tree Star) (Extended Data Fig. 7a). To detect basal ROS levels, cells were incubated with CellROX green reagent for 1 hour at 37°C.

For Cisplatin and BSO treatments, U2OS pHyPer-NLS cells^52^ were treated for 1 hour. Cells were analyzed on a Novocyte instrument (ACEA Biosciences) by detecting the signal at 488 wavelength which represents the oxidized form of the reporter and the signal at 405 wavelength which represents the reduced form (Extended Data Fig. 7b).

### Glutathione detection

Glutathione detection was performed according to the manufacturer’s instructions GSH-Glo™ Glutathione Assay; Promega, V6911). Briefly, U2OS cells were treated with BSO (10 and 40 µM) for 1 and 4 hours followed by an incubation with the 1X GSH-Glo™ Reagent for 30 minutes at room temperature in the dark. The Luciferin Detection Reagent was then added for 15 minutes in the dark and luminescence was measured using the Clariostar Plus (LBG Labtech).

### Clonogenic assays and Bliss synergy score calculations

Cells were washed with PBS, trypsinized, and passed through a 40 µm cell strainer (Falcon, #352340) to eliminate aggregates. U2OS and RPE-1 cells were seeded at a density of 30 and 20 cells respectively per well into black-walled, clear-bottom 96-well plates (Greiner, #655090) and incubated at 37 °C in a humidified atmosphere with 5% CO₂. Six hours after seeding, cells were treated for 1 h with cisplatin (0.5 µM) or vehicle control. Following the treatment, ATR inhibitor VE-821 (ATRi, 250 nM) and/or PARP inhibitor Olaparib (PARPi, 100 nM) were added chronically to the medium containing or not cisplatin (0.5 µM) for 7-8 doubling time.

Cells were fixed in 2% (w/v) paraformaldehyde (Sigma, #47608) containing Hoechst 33342 (2 µg/mL; Sigma, #B2261), and incubated overnight at 4 °C. The following day, wells were washed with PBS containing Ca²⁺ and Mg²⁺, and fresh PBS was added using a Multidrop Combi Reagent Dispenser (Thermo Fisher Scientific).

Plates were imaged at 2× magnification using the DAPI channel (λₑₓ: 405 nm; λₑₘ: 447/60 nm) on a Nikon Eclipse Ti2 inverted microscope equipped with a Crest V2 spinning disk confocal system (CrestOptics). Nuclear regions of interest (ROIs) were segmented using the General Analysis 3 module within NIS-Elements software (Nikon). A clone was defined as a cluster of ≥20 nuclear ROIs located within a maximum distance of 40 pixels (approximately 133.5 µm) and 20 pixels (approximately 66.7 µm) from each other for RPE and U2OS cells, respectively. Results were expressed as percentage of the corresponding untreated control (set as 100%).

For synergy score calculation, clonogenic survival was performed as previously mentioned with the following doses of treatment: cisplatin (0, 0.25 µM, 0.5 µM, 1 µM); ATR inhibitor VE-821 (ATRi, 125 nM, 250 nM, 500 nM); PARP inhibitor Olaparib (PARPi; 50 nM, 100 nM, 200 nM, or 400 nM).

Synergy score was calculated with the Bliss method using SynergyFinder+^68^.

## Quantification and statistical analysis

All statistical analyses were performed using GraphPad Prism software. Significance thresholds were defined as follows: ns, non-significant, ∗ p < 0.05, ∗∗ p < 0.01, ∗∗∗ p < 0.001, ∗∗∗∗ p < 0.0001.

For fiber-based assays including the DNA fiber assay, S1 nuclease-modified fiber assay, and SMAG assay statistical significance was determined using the Kruskal-Wallis test followed by Dunn’s multiple comparisons test. The same statistical approach was used for immunofluorescence and PLA quantifications.

For reactive oxygen species (ROS) and Glutathione (GSH) measurements, statistical significances were determined using one-way ANOVA followed by Tukey’s multiple comparisons test.

For clonogenic survival assays, statistical significances were determined using two-way ANOVA followed by Tukey’s multiple comparisons test. For synergy scores, statistical significances were assessed using one-way ANOVA followed by Tukey’s multiple comparisons test.

